# A stem-cell model of the human secondary chorion reveals stromal regulation of epithelial identity

**DOI:** 10.64898/2026.12.14.773907

**Authors:** Aman Mahajan, Wallis W. Boyd, Ryan L Lim, Miaoci Zhang, Walter Piszker, Jonathan S. Weissman, Richard She, Mijo Simunovic

## Abstract

The human secondary chorion emerges as extraembryonic mesoderm expands into primary villi, a process that rapidly brings the nascent stroma into contact with an already differentiating trophoblast epithelium. The early timing of this transition has made the emergence of the human placental villus particularly difficult to study experimentally. Here we reconstruct the secondary chorion from human pluripotent stem cells. We first generate an integrated embryo-fetal map using published transcriptomes spanning the zygote through the late first trimester and encompassing all major extraembryonic mesodermal tissues of the chorion, amnion and yolk sac. Guided by the regional identities resolved in this map, we derive extraembryonic mesoderm at very high yield and direct its differentiation toward a chorio-amniotic identity. We then generate three-dimensional assembloids by introducing independently derived trophoblast to preformed aggregates of chorionic mesoderm. In the majority of assembloids, the two tissues self-organize into a layered arrangement reminiscent of tissue architecture of the secondary chorion. In the models, there is a substantial stromal core enveloped by a layer of villous cytotrophoblast, itself surrounded by a syncytium characterized by prominent lacunar-like cavities. Within the stromal core, we also observe the emergence of branched networks suggestive of endothelial differentiation. By experimentally juxtaposing these two tissues, we approximate the rapid transition from the primary to the secondary chorion, allowing us to probe how the acquisition of stroma influences trophoblast fate. Unexpectedly, we find that chorionic mesoderm biases trophoblast fate toward a column-associated progenitor state and coordinately upregulates the hemidesmosomal program. One of the most strongly induced genes encodes collagen XVII, known to mediate the anchorage of epidermal stem cells to the basement membrane. Selective knockdown of *COL17A1* in trophoblast induces transcriptional changes consistent with premature extravillous differentiation. Our approach to modeling the human secondary chorion opens a new window to dissecting the mechanisms underlying human choriogenesis.

## Introduction

The chorionic villus is the basic structural unit of the placenta. It is assembled in stages from two developmentally distinct lineages: the trophectoderm and the extraembryonic mesoderm (xEMm). Near the end of the second week after fertilization, primary villi consist of cores of proliferating cytotrophoblast lined by syncytiotrophoblast (SCT). Within days, xEMm expands into the trophoblast (TB) projections to form the stromal core generating the secondary villi^1,2^. The outer epithelium maintains a renewing progenitor pool of villous cytotrophoblast (VCT) that replenishes SCTs responsible for exchange and endocrine functions and, at sites of uterine attachment, forms the anchoring cell columns that give rise to invasive extravillous trophoblast (EVT).

The rapid establishment of this close stromal-epithelial architecture throughout the villi raises the possibility that crosstalk between the two tissues helps direct TB development. This relationship is particularly suggestive at anchoring villi, where proliferative TB at the base of the cell column lies immediately adjacent to the stromal core across the basement membrane and displays a distal gradient of EVT differentiation^3^. A stromal niche role has a precedent in other self-renewing epithelia, where spatially organized mesenchymal populations regulate the balance between progenitor maintenance and differentiation, such as in the intestinal crypt or alveolar epithelial progenitors in the distal lung^4–6^. Indeed, prior work using villous explants suggests stromal-secreted WNT signaling promotes TB proliferation^7^, however whether chorionic mesoderm regulates TB progenitor identity, and how its crosstalk might be coupled to remodeling of the basal epithelial interface, remains unknown.

The primary-to-secondary transition is particularly compelling because the stroma populates an epithelium that has already begun to differentiate. The early timing of this transition makes these interactions difficult to study directly in human tissue. We recently developed a human pluripotent stem (hPS) cell model that uses Hippo pathway modulation to reconstruct the progression from trophectoderm specification to the major lineages of the secondary chorion^8^. However, mesoderm co-emerges in this system during TB differentiation, making it challenging to isolate the stromal contribution to the epithelial cell fate program. Isolating the stromal contribution therefore requires a separately derived, developmentally matched xEMm population.

As the extraembryonic coelom forms, it separates somatic mesoderm associated with the amnion and chorion from splanchnic mesoderm surrounding the yolk sac^9^. Although the cellular origins of these populations in humans remain unresolved^10,11^, their regional diversification is already detectable prior to gastrulation^9,12–14^. According to spatial profiling of a CS8 human embryo, xEMm progenitors occupy the outer embryonic disc and partition along broadly splanchnic and somatic trajectories^14^. The splanchnic population extends into the yolk sac and contributes to the blood islands, whereas the somatic population expands toward the amnion and into the TB villous core, forming the amniotic and chorionic stroma^9,15^.

Although several studies have differentiated hPS cells into xEMm-like states^16–21^, many studies appear to report mixed populations, and their correspondence to specific fetal mesodermal lineages remains unresolved. Generating a matched xEMm population is crucial, as studies in various systems demonstrate that stromal instruction is tissue-specific: organ-matched mesenchyme supports appropriate epithelial differentiation and morphogenesis^22^. We hypothesize that mesodermal recruitment does more than establish the stromal core: it creates an instructive niche that shapes the TB progenitor hierarchy and drives remodeling of the basal epithelial interface. We therefore set out to establish a stem-cell model of the primary-to-secondary villus transition, combining independently derived TB with developmentally matched xEMm to reconstruct the emerging stromal-epithelial interface.

## Results

### Embryo-fetal developmental atlas guides high-yield extraembryonic mesoderm differentiation

To reconstruct the stromal-epithelial interface of the secondary villus (**Figure 1a**), we first needed to derive xEMm with the appropriate developmental identity. The overlapping molecular programs among related xEMm states, shared also with embryonic mesoderm, make regional identity difficult to establish without a developmental reference encompassing both the intended lineage and closely related alternative fates. We therefore constructed an integrated embryonic-fetal transcriptomic reference spanning the zygote through the first trimester, by extending the published early human embryo reference^23^, with datasets from the CS8 embryo^15^, first-trimester chorion^24,25^, amnion^26^ and yolk sac^27^. To bridge the sparsely sampled developmental interval between early human xEMm and first-trimester stroma, we also incorporated E10-E14 cynomolgus amnion and extraembryonic mesenchyme^28^ (**Figure 1b** and **Supplementary Figure 1a**).

**Figure 1.**
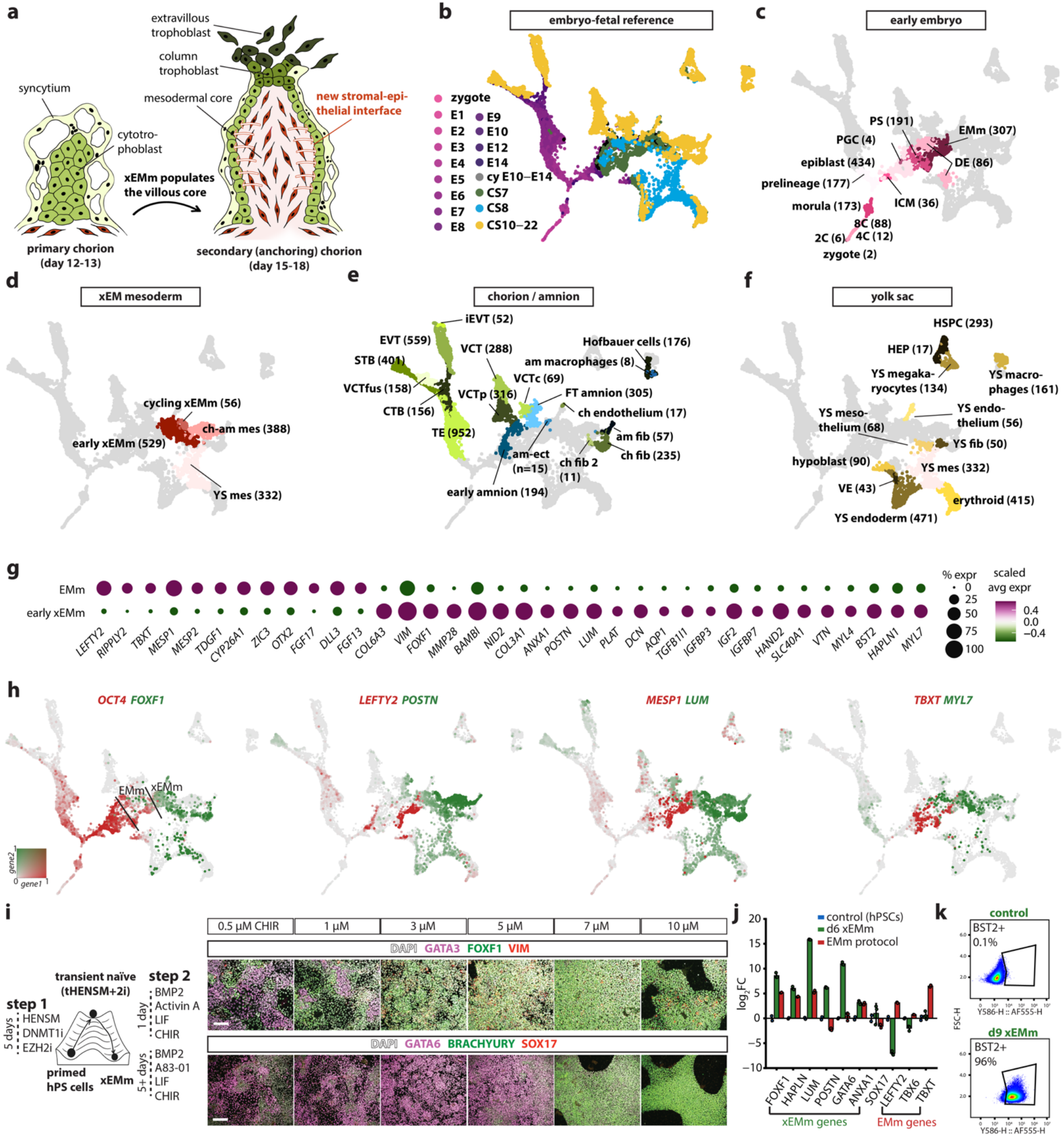
An integrated embryonic-extraembryonic developmental reference guides directed extraembryonic mesoderm differentiation. (a) Schematic of the primary-to-secondary chorionic villus transition, illustrating the entry of xEMm into the TB core and a rapid establishment of the stromal-epithelial interface. (b) Integrated embryonic-extraembryonic single-cell reference encompassing human embryo, chorion, amnion and yolk-sac datasets together with E10-E14 cynomolgus amnion and extraembryonic mesenchyme. (c-f) Selected developmental compartments highlighted within the same integrated reference: (c) early embryonic populations, (d) xEMm, (e) chorionic and amniotic populations, and (f) yolk-sac populations. Numbers in parentheses indicate the number of reference profiles (individual cells or aggregated pseudocells) in each annotated population. (g) Dot plot of selected differentially expressed genes distinguishing early xEMm from embryonic mesoderm (EMm). (h) Paired gene-expression overlays across the integrated reference, comparing representative embryonic- and extraembryonic-associated genes. (i) Left, schematic of transient naïve resetting followed by two-stage xEMm induction. Right, representative IF across a CHIR99021 concentration series. Scale bar, 100 µm. (j) RT-qPCR comparison of xEMm-associated and embryonic-mesoderm-associated genes in hPSC controls, day-6 xEMm cultures and nascent embryonic mesoderm cultures. Expression is reported as log₂ fold change relative to mTeSR-cultured hPSC controls; *n* = 3 biological replicates for xEMm and *n* = 2 for embryonic mesoderm and controls. (k) Representative flow cytometry for BST2 in hPSC controls and day-9 xEMm cultures.

We refined the cell-type annotations across the integrated datasets through neighborhood-based analysis and local reclustering (**Supplementary Figure 1b,c**; **Methods**). The resulting embryo-fetal reference preserved the developmental organization of the early embryo while resolving the major fetal compartments of the chorion, amnion and yolk sac, including their TB, stromal, endothelial and hematopoietic populations (**Figure 1b-f**). Focusing on mesoderm, we could clearly distinguish embryonic from extraembryonic populations (**Figure 1c,d**). Within xEMm, we resolved early and cycling populations, contributed predominantly by CS7 and CS8 embryos, alongside more regionally specialized populations, contributed predominantly by first-trimester datasets. We distinguished yolk-sac mesoderm from a broader fetal-membrane population, which we annotated as chorio-amniotic mesoderm based on its transcriptional association with both chorionic and amniotic fibroblasts (**Figure 1d-f**). We thus resolved the distinct regional identities of xEMm associated with the somatic and splanchnic compartments within a common developmental reference, providing a framework for directing and benchmarking stem-cell differentiation toward specific extraembryonic stromal tissues.

We next used the integrated reference to identify genes distinguishing early xEMm from primitive-streak-derived embryonic mesoderm. Differential expression revealed enrichment of *LEFTY2*, *MESP1*, *MESP2* and *TBXT* in embryonic mesoderm, and *COL3A1*, *AQP1*, *FOXF1*, *ANXA1* and extracellular-matrix genes including *POSTN*, *LUM* and *DCN* in xEMm (**Figure 1g** and **Supplementary Figures 1d,e**). Mapping these genes across the full reference showed that *LEFTY2* and *POSTN*/*LUM* sharply divided embryonic from xEMm populations. In contrast, *FOXF1*, commonly used as an xEMm marker, showed broader expression extending into embryonic mesoderm (**Figure 1h**).

Guided by these markers, we sought to develop a directed differentiation protocol for xEMm. We started from primed hPSCs transiently reset to a naïve-like state by five days of culture in human enhanced naïve stem cell medium (HENSM) supplemented with DNMT1 and EZH2 inhibitors (tHENSM+2i), previously shown to confer stromal potential as part of a broader chorionic population⁸. We systematically varied BMP2, CHIR99021 and Activin A/A83-01 signaling to maximize xEMm induction while minimizing off-target TB, amnion and endodermal differentiation. We identified a protocol combining BMP2, CHIR99021 and LIF, with an initial Activin A pulse followed by Nodal inhibition (**Figure 1i**). Removal of CHIR99021, BMP2, Activin A or A83-01 markedly reduced mesodermal induction, often accompanied by increased GATA3 expression (**Supplementary Figure 2b**). In particular, CHIR99021 dosage critically determined mesodermal identity: low concentrations produced a mixture of FOXF1+GATA6+ mesodermal and GATA3+ TB/amnion cells, intermediate concentrations favored broad FOXF1+VIM+GATA6+ xEMm induction, whereas higher concentrations induced BRACHYURY with loss of GATA6, consistent with a shift toward embryonic mesoderm (**Figure 1i** and **Supplementary Figure 2a**).

We compared the optimized xEMm condition with nascent embryonic mesoderm generated independently from primed hPSCs at a comparable differentiation time. While *FOXF1* was expressed in both conditions, *POSTN*, *HAPLN1*, *ANXA1* and *LUM* were substantially higher in xEMm, whereas *TBXT*, *LEFTY2* and *TBX6* were substantially higher in embryonic mesoderm (**Figure 1j**). Immunostaining confirmed broad expression of collagen IV, FOXF1, BST2, GATA6, and HAND1 with little detectable BRACHYURY, GATA3, or TBX6 (**Supplementary Figure 2c**). Flow cytometry showed BST2 expression in 96% of cells, indicating a direct derivation of xEMm at nearly perfect yield (**Figure 1k**).

### Single-cell profiling reveals progression toward a chorio-amniotic stromal program

Having established a high-yield xEMm differentiation, we next prolonged the culture to promote a more regionally specialized stromal identity. We collected single-cell transcriptomes on days 6 and 12 (**Figure 2a**). Unsupervised clustering resolved three major xEMm populations broadly expressing *COL3A1*, *AQP1*, *LUM*, *GATA6* and *FOXF1*, alongside a very small epithelial off-target population expressing *EPCAM*, *KRT7*, *ITGA2* and *HLA-G* which we denoted as TB-like (**Figure 2b,c**). We annotated the three xEMm populations as *MKI67*+, *TOP2A*+, *PIF1*+ cycling *in vitro* (IV) xEMm, *TAGLN*+, *SERPINE2*+, *SLN*+, *RSPO2*+ IV xEMm-a and *POSTN*+, *BST2*+, *IGFBP5*+ IV xEMm-b (**Figure 2b,c**). Several genes identified from the *in vitro* clusters showed corresponding expression domains across the embryonic-fetal reference (**Supplementary Figure 3a**). Consistent with the single-cell data, immunostaining on days six, nine and 12 showed persistent GATA6 and BST2 expression with little detectable off-target BRACHYURY, SOX17, TBX6, GATA3 or KRT7, with day-12 cultures nearly uniformly expressing broad xEMm markers BST2 and HAND1 (**Supplementary Figure 3b**).

**Figure 2:**
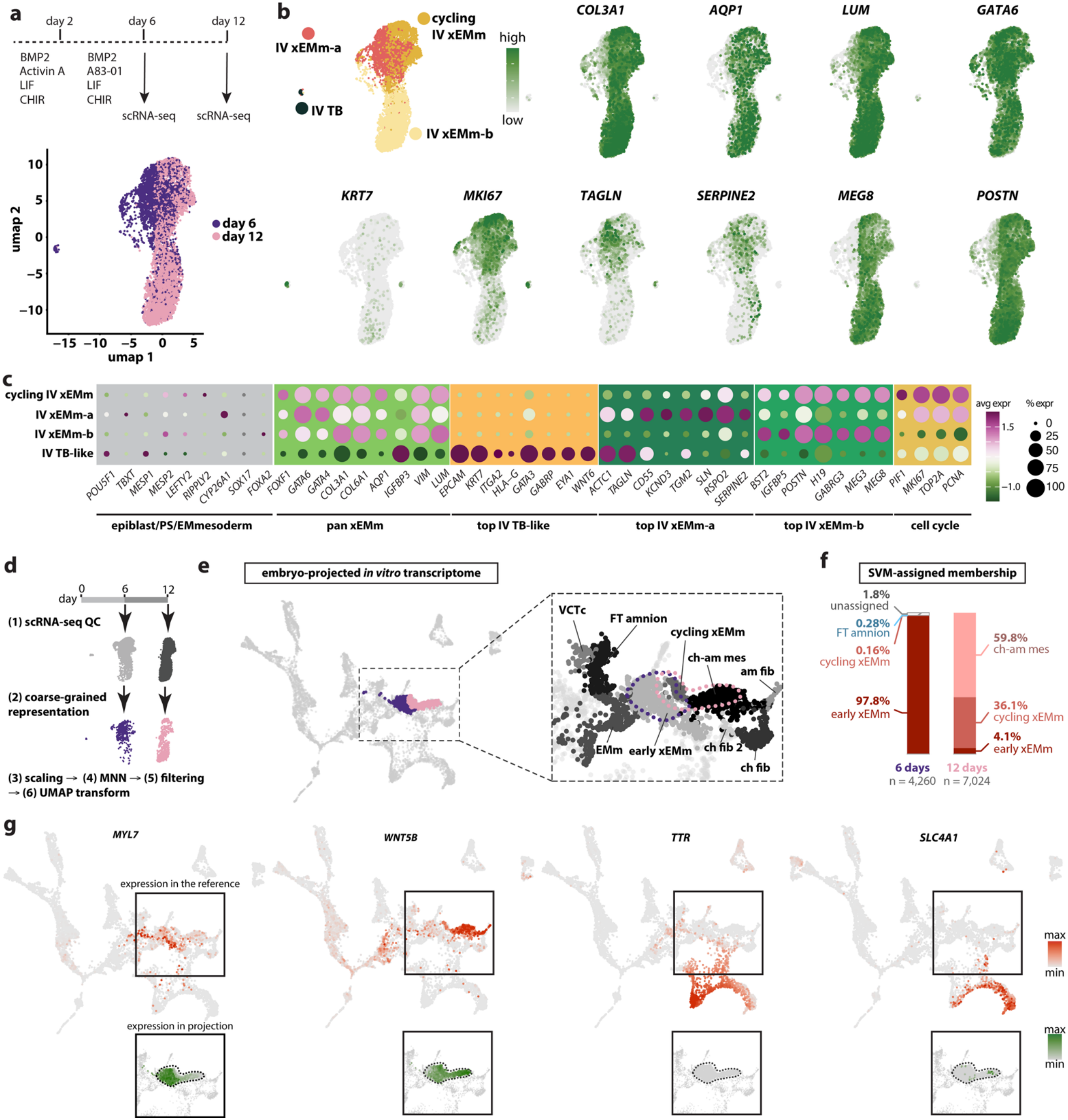
Single cell profiling and stage matching of xEMm differentiation. **(a)** Schematic of extended xEMm differentiation and collection of single-cell transcriptomes. UMAP shows the combined day-6 and day-12 transcriptomes colored by time point. **(b)** Unsupervised clustering and representative gene expression profiles. **(c)** Dot plot of selected genes across the four *in vitro* clusters. **(d)** Schematic of the stage-matching workflow. **(e)** Stage matching of day-6 and day-12 transcriptomes against the embryonic-extraembryonic reference. Left, projected *in vitro* transcriptomes across the full reference; center, reference annotations within the xEMm region; right, corresponding projection of the *in vitro* cells. **(f)** Classification of projected neighborhoods based on SVM-trained model on 20 dimensions in the reference. **(g)** Expression of selected genes associated with early xEMm, later xEMm/chorio-amniotic mesoderm or yolk-sac mesoderm. For each gene, red indicates expression in reference cells only, while green indicates expression in the projected *in vitro* query cells only, placed in the same reference space. The dotted line represents an approximate boundary of projected cells.

To more rigorously validate the developmental identity of the *in vitro* xEMm populations, we stage-matched single cell transcriptomes against our extended embryonic-fetal reference. We used the published projection framework of Zhao and colleagues^23^, in which query transcriptomes are scaled and aligned to the corrected high-dimensional reference space through mutual-nearest-neighbor matching and visualized using the saved reference UMAP transform (**Figure 2d**). We first benchmarked the projection approach into our embryo-fetal reference by projecting two independent datasets not used in integration, mesodermal populations from the CS6 human embryo^14^ and the stromal and epithelial populations from the second-trimester smooth chorion^29^. Indeed, the mesodermal populations from both datasets aligned within their corresponding developmental compartments, with spatially annotated CS6 yolk sac mesoderm overlapping with the yolk sac mesoderm in our reference and placental stroma of both datasets overlapped with the chorio-amniotic mesoderm and chorionic fibroblasts in our integrated reference (**Supplementary Figure 4a-c**).

We then projected our *in vitro* derived xEMm cells into the map. Projection of our day-6 and day-12 transcriptomes revealed a marked temporal shift from early xEMm toward chorio-amniotic mesoderm (**Figure 2e**). Independently of the 2D UMAP visualization, we classified the projected neighborhoods using a support vector machine (SVM) trained on the 20-dimensional reference embedding (**Methods**). After propagating these labels to constituent cells, nearly all day-6 cells were assigned to early xEMm, whereas by day 12, ∼60% were assigned to chorio-amniotic mesoderm and ∼40% to cycling xEMm (**Figure 2f**).

We also confirmed this progression by examining the expression of genes we found to be specifically associated with regional xEMm maturation based on the embryo-fetal reference. *MYL7*, which we found to be enriched in early xEMm across developmental time, indeed decreased from day 6 to day 12, whereas *WNT5B* and *KLF4*, which we found to be associated with later extraembryonic stromal populations, increased in our *in vitro* transcriptomes (**Figure 2g** and **Supplementary Figure 4d,e**). By contrast, genes we found to specifically mark yolk-sac mesoderm, including *TTR*, *SLC4A1* and *APOA2*, showed little expression in our cultures (**Figure 2g** and **Supplementary Figure 4d,e**).

Together, these results show that prolonged differentiation under CHIR/LIF/A83-01/BMP2 conditions favors a chorio-amniotic stromal program, with little evidence of yolk-sac or embryonic mesoderm identity. We therefore used day-12 xEMm for subsequent assembly with TB.

### xEMm and trophoblast self-organize into a 3D model of the secondary chorion

We next asked whether independently derived xEMm and TB could self-organize into the stromal-epithelial architecture of the secondary chorion. In vivo, xEMm enters pre-existing primary villi and establishes a stromal core immediately beneath the TB epithelium. To reconstruct this organization, we first aggregated day-12 xEMm in microwells supplemented with 0.5% Matrigel to promote aggregation. The following day, we introduced dissociated day-12 TB cells generated using our recent approach based on the Hippo pathway^8^. After 24 h of co-aggregation, we transferred the structures to suspension agitation culture (**Figure 3a**). Chimeric aggregates made from RUES2-H2B-iRFP-derived xEMm and RUES2-derived TB confirmed reproducible incorporation of the stromal population (**Figure 3b**).

**Figure 3.**
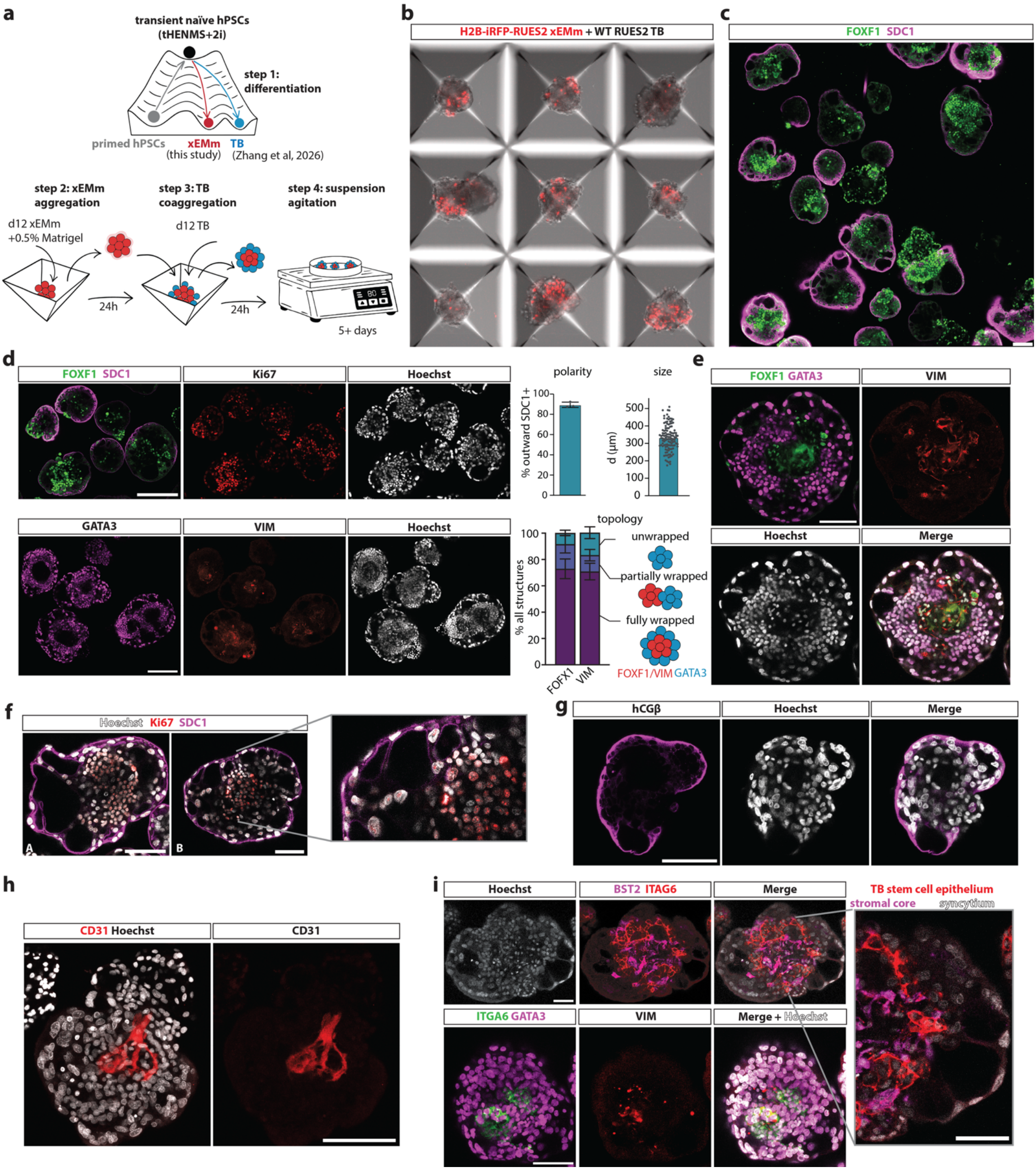
A 3D stem-cell model recapitulates the stromal-epithelial architecture of the secondary chorion. (a) Schematic of the assembloid protocol. Independently derived day-12 xEMm cells are aggregated in microwells supplemented with 0.5% Matrigel for 24 h, followed by co-aggregation with day-12 TB cells for another 24 h and transfer to suspension agitation culture. (b) Representative live images of chimeric assembloids generated from RUES2-H2B-iRFP-derived xEMm and unlabeled RUES2-derived TB. (c) Large field of view IF showing consistent organization of FOXF1+ stromal cores surrounded by SDC1+ syncytial TB across multiple assembloids. (d) Quantification of assembloid organization showing outward-facing SDC1+ polarity, aggregate diameter and stromal-epithelial topology. (e) Confocal images showing a FOXF1+VIM+ stromal core enclosed by GATA3+ TB. (f) Confocal images highlighting prominent lacunar-like cavities within the outer SDC1+ syncytial compartment, with Ki67+ proliferative cells expressed in the assembloid core. (g) IF showing hCGβ expression in the outer syncytial layer. (h) Representative branched CD31+ endothelial-like structures within the stromal core. (i) IF showing ITGA6+ VCT lining the BST2+ or VIM+ stromal compartment beneath the outer syncytium. Scale bars, 200 µm (d), 100 µm (c, e, h), 50 µm (i-upper row), 100 µm (i-bottom row).

Within five days, most assembloids developed an internal stromal compartment surrounded by an outer TB layer. Immunostaining revealed highly reproducible FOXF1+ stromal cores enclosed by SDC1+ syncytial TB across the culture (**Figure 3c**). We characterized their organization by measuring aggregate size and additionally with immunostaining for FOXF1/SDC1 and VIM/GATA3 to quantify stromal-epithelial topology as well as outward-facing syncytial polarity (**Figure 3d**). Most assembloids ranged between 250 and 500 µm in diameter. Approximately 88% exhibited outward syncytial polarity, and 70% developed a fully enclosed stromal core (**Figure 3d**).

Confocal imaging of individual assembloids showed compact FOXF1+VIM+ stromal cores enclosed by a largely continuous GATA3+ TB compartment (**Figure 3e**). The outer syncytial layer contained prominent lacunar-like cavities (**Figure 3f**) and robust hCGβ expression (**Figure 3g**), consistent with syncytial differentiation (see a gallery of structures in **Supplementary Figure 5**). The internal stroma also showed evidence of further differentiation, with a subset of assembloids developing branched CD31+ structures, including small interconnected endothelial-like networks (**Figure 3h**). Most importantly, the assembloids reproduced the layered relationship between chorionic stroma and the TB progenitor compartment. ITGA6+ VCT formed an internal epithelial layer immediately adjacent to BST2+/VIM+ stroma, while the more differentiated syncytial TB occupied the exterior (**Figure 3i**). Together, these results establish a 3D stem-cell model of the human secondary chorion that recapitulates the major chorionic cell populations and their characteristic spatial organization, enabling us to investigate how the newly established stromal niche influences TB fate.

### Chorionic mesoderm promotes a proliferative column-associated TB program

We next investigated whether the introduction of a substantial stromal compartment influences TB state. We first compared our assembloids with the previously developed early chorion model^8^ at a matched TB differentiation stage, five days after transfer to 3D culture. At this stage, the assembloid model (from the present study) contains a substantially larger xEMm core (**Figure 4a**). Interestingly, the assembloids contained a markedly more extensive ITGA6+ VCT compartment, together with a pronounced increase in CLDN6+ cells within the TB layer surrounding the stroma (**Figure 4a**). In our previous work, we identified CLDN6 as a marker of column-associated TB, a population that arises along the VCT-to-EVT trajectory and retains both villous and invasive potential^8^. In anchoring villi, proliferative progenitors reside at the proximal column, while cells progressively acquire EVT characteristics toward its distal end^3^. The expansion of both ITGA6+ and CLDN6+ populations therefore suggested that chorionic mesoderm might selectively support the multipotent column-associated state.

**Figure 4.**
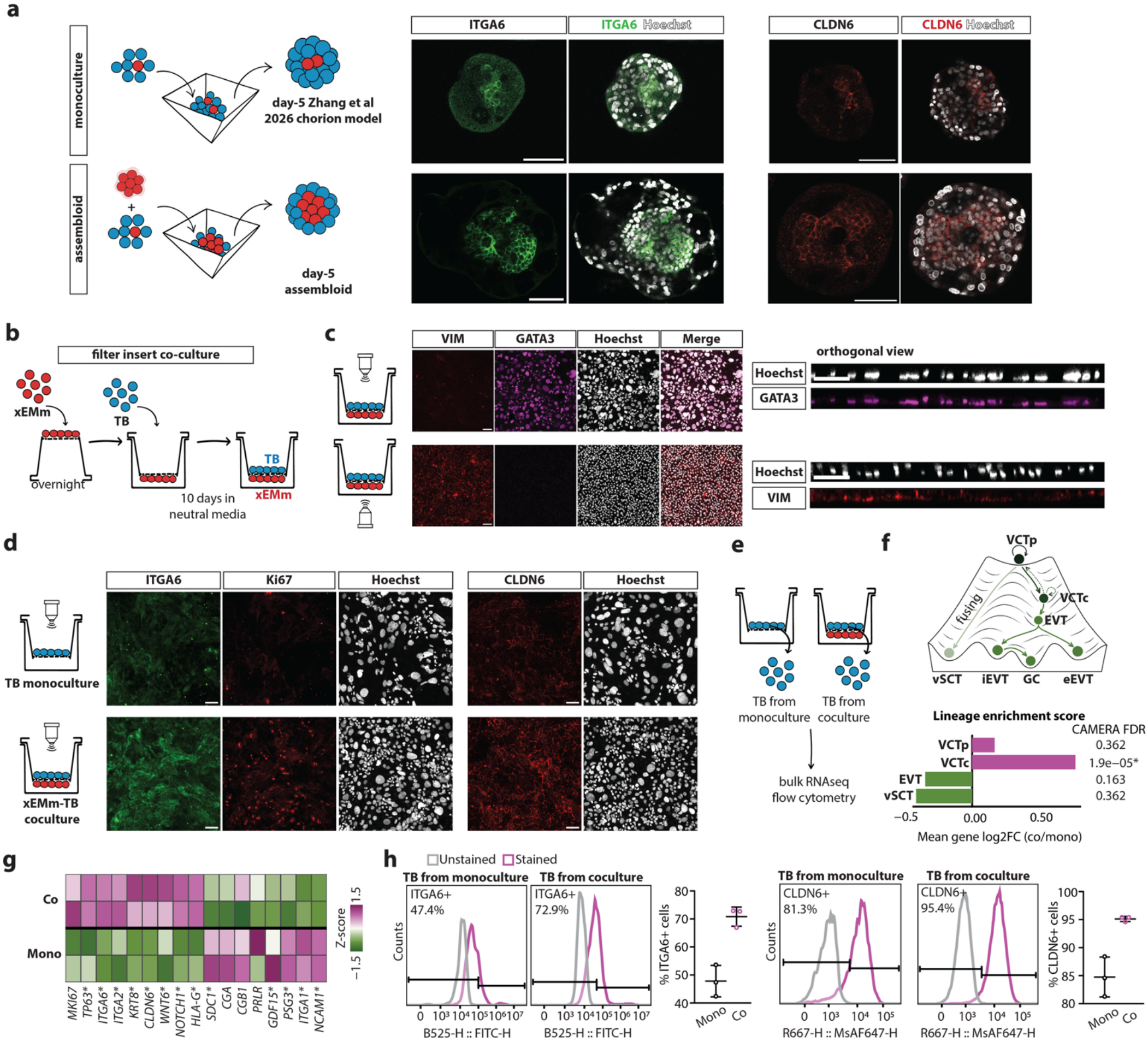
Chorionic mesoderm promotes a column-associated TB program in 3D assembloids and filter co-cultures. (a) Schematic and representative IF comparing day-5 chorion models generated following Zhang et al.^8^ with assembloids at a matched TB differentiation stage. ITGA6 and CLDN6 staining highlights expanded VCT and column-associated TB populations in assembloids. (b) Schematic of the compartmentalized filter co-culture assay, with independently derived xEMm and TB cultured on opposite sides of a porous membrane. (c) Representative IF and orthogonal views of the filter co-culture, showing separate VIM+ xEMm and GATA3+ TB layers. (d) IF comparing ITGA6, Ki67 and CLDN6 expression in TB monoculture and xEMm-TB co-culture after 10 days in nutrient-only medium. (e) Experimental workflow for separately recovering the TB compartment from monoculture and co-culture for bulk RNA-seq and flow cytometry. (f) Changes in reference-derived TB lineage programs, defined externally from the first trimester placenta atlas^24^. Bars represent the mean edgeR-estimated log2 fold change (co-culture/monoculture) across genes in each program. FDR values were calculated using CAMERA. (g) Heatmap of selected TB lineage-associated genes from bulk RNA-seq of TB monoculture (Mono) and co-culture (Co), showing gene-wise Z-scores. Columns represent genes and rows represent biological replicates (*n* = 2 per condition). (h) Representative flow-cytometry histograms and quantification of ITGA6+ and CLDN6+ cells in TB monoculture and xEMm-TB co-culture. Dots represent independent biological replicates. Scale bars, 100 µm (a), 50 µm (c,d).

To examine this response independently of changes in 3D tissue architecture, we developed a compartmentalized filter co-culture assay in which independently derived xEMm and TB are seeded on opposite sides of a porous membrane (**Figure 4b**). This configuration established a reproducible stromal-epithelial interface between confluent VIM+ mesoderm and GATA3+ TB layers, while allowing each compartment to be recovered separately for downstream analysis (**Figure 4c**). After 10 days in nutrient-only medium, TB exposed to xEMm showed increased ITGA6 and CLDN6 staining, together with more Ki67+ cells, compared with TB monoculture, supporting observations in 3D assembloids (**Figure 4d**).

We next examined how stromal co-culture altered the transcriptional state of TB. We separately recovered TB from monoculture and co-culture for bulk RNA-seq (**Figure 4e**). To determine whether the response reflected a general increase in proliferative VCT or preferential induction of a particular TB state, we defined lineage-specific gene programs using the published first-trimester placenta reference^24^. These comprised proliferative VCT (VCTp), column-associated VCT (VCTc), EVT and syncytial TB (SCT), with each program defined by identifying sets of genes whose expression peaks in each population along the TB trajectory (**Figure 4f**; **Methods**). Strikingly, stromal co-culture induced a strong and significant increase in the VCTc program, whereas other programs showed either an increasing (VCTp) or decreasing trends (EVT, SCT), although nonsignificant (**Figure 4f**).

Consistent with this result, co-cultured TB showed increased expression of column-associated genes including *ITGA2*, *CLDN6*, *WNT6* and *NOTCH1*, accompanied by proliferative and villous-associated genes such as *MKI67*, *TP63*, and *ITGA6* (**Figure 4g**). By contrast, genes associated with more differentiated TB states, including SCT markers *SDC1*, *GDF15* and *PSG3*, showed reduced expression. Finally, flow cytometry of the separately recovered TB compartment confirmed a substantial increase in ITGA6+ and CLDN6+ populations following stromal co-culture (**Figure 4h**).

Together, the 3D assembloid and filter co-culture experiments demonstrate that chorionic mesoderm actively influences the TB hierarchy, with a particularly selective effect on the proliferative column-associated population. These findings establish a to-date unknown instructive role for the chorionic stromal niche in regulating TB progenitor identity, beyond its structural contribution to the developing villus.

### A stromal-induced collagen XVII anchorage program regulates TB differentiation

Having established that chorionic mesoderm preferentially promotes column-associated TB, we asked whether stromal crosstalk also influences the basal epithelial interface. In anchoring villi, proliferative TB at the base of the column lies immediately adjacent to chorionic stroma, separated by the basement membrane. We first examined extracellular matrix (ECM) and epithelial-anchorage programs in the separately recovered TB compartment following co-culture. There was a strong, coordinated induction of collagens, laminins, other basement-membrane components, integrin receptors and hemidesmosome-associated genes (**Figure 5a**). Importantly, this response arose within TB itself, rather than simply reflecting matrix production by the adjacent mesoderm. Among the most strongly upregulated genes was *COL17A1*, together with *LAMA1*, *LAMA3*, *LAMA5* and *ITGB4* (**Figure 5b**). *COL17A1* encodes collagen XVII (COL17), a transmembrane component of hemidesmosomes involved in epithelial attachment to the basement membrane.

**Figure 5.**
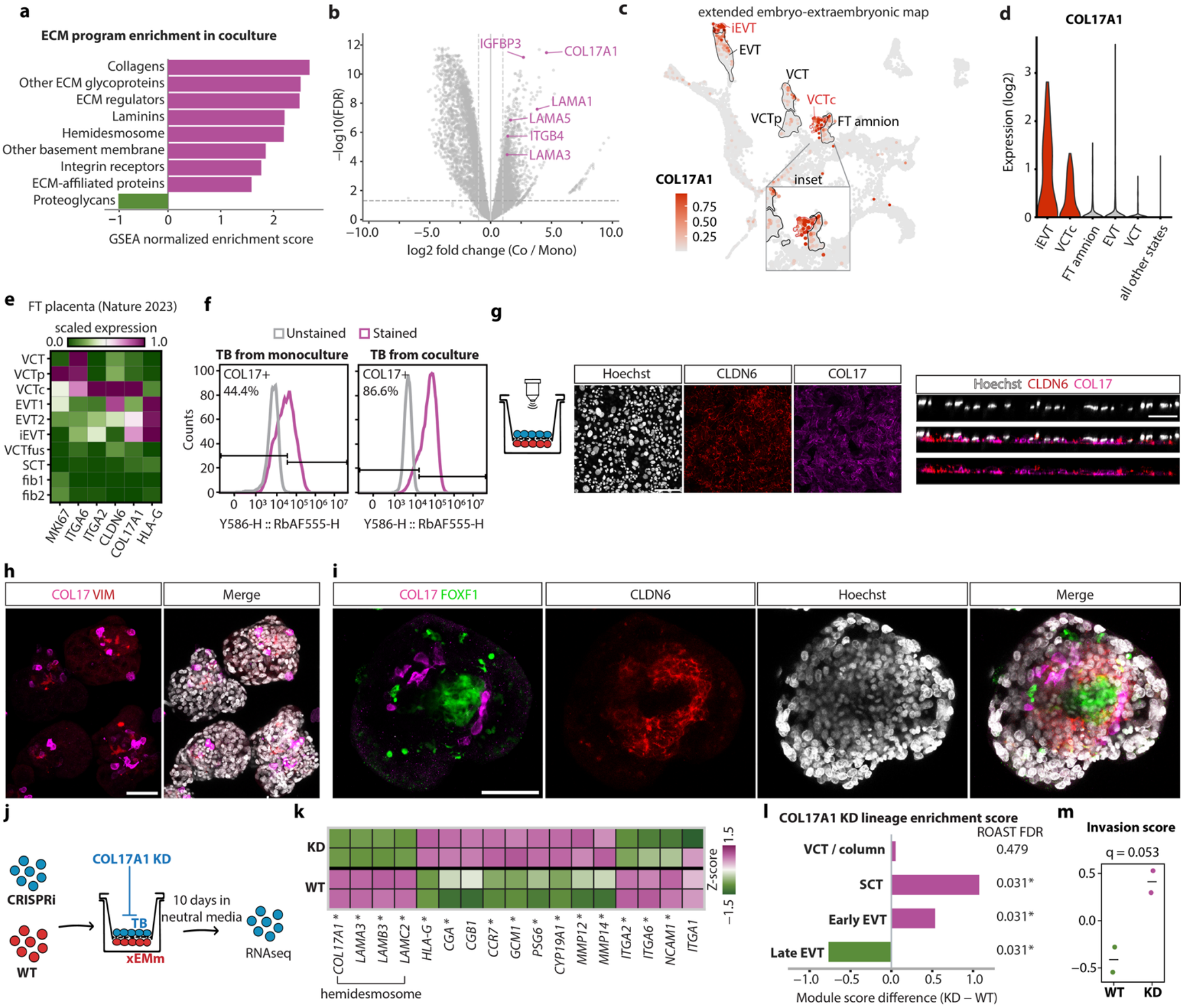
Chorionic mesoderm induces a COL17-dependent basal-anchorage program that regulates TB differentiation. (a) Gene-set enrichment analysis of ECM and basal-anchorage programs in TB from xEMm co-culture compared with monoculture. Bars represent normalized enrichment scores (NES), with positive values indicating increased expression in co-culture. (b) Volcano plot of differentially expressed genes in TB co-culture versus monoculture, highlighting *COL17A1* and selected basement-membrane and epithelial-anchorage genes. (c) Expression of *COL17A1* across the integrated embryonic–extraembryonic reference, highlighting its distribution in column-associated VCT (VCTc) and invasive EVT (iEVT). Inset shows an enlarged view of the VCTc region. (d) Violin plots quantifying *COL17A1* expression across selected populations from the integrated reference. (e) Heatmap of selected TB markers across fetal populations from the published first-trimester placental atlas^24^, showing scaled gene expression and the overlapping distribution of *COL17A1* and *CLDN6* in column-associated TB. (f) Representative flow-cytometry histograms comparing COL17 expression in TB monoculture and xEMm–TB co-culture. Unstained controls are shown in gray and stained populations in magenta. (g) Representative en-face and orthogonal IF views of the TB layer in filter co-culture, showing COL17 and CLDN6 expression. (h) Representative IF of 3D chorion assembloids showing COL17 expression adjacent to VIM+ stroma. (i) Higher-magnification IF showing COL17 expression at the stromal–epithelial boundary, adjacent to FOXF1+ xEMm and overlapping with CLDN6+ TB. (j) Schematic of the COL17A1 knockdown experiment. TB derived from a degron-inducible CRISPRi line targeting *COL17A1* was co-cultured with WT xEMm, with knockdown initiated prior to seeding. After 10 days, the TB compartment was selectively recovered for bulk RNA-seq. (k) Heatmap of selected basal-anchorage and TB differentiation-associated genes comparing COL17A1-KD with WT TB in co-culture, showing scaled expression (Z-scores). (l) Changes in atlas-derived TB state-associated gene modules following COL17A1 KD. Bars show mean KD minus mean WT module scores; each sample’s score is the mean gene-wise standardized expression of signature genes. FDR denotes Benjamini-Hochberg-adjusted P values from two-sided ROAST tests across the four modules. *FDR < 0.05; n = 2 biological replicates per condition. (m) Invasion-associated transcriptional scores calculated using published gene coefficients, excluding COL17A1, in WT and COL17A1 KD TB. Dots represent biological replicates (*n* = 2 per condition); horizontal lines indicate means; q denotes the Benjamini-Hochberg-adjusted P value from a two-sided signed ROAST test.

We next examined the developmental distribution of *COL17A1* across our integrated embryonic-fetal reference. Its expression was strongly concentrated in column-associated VCT (VCTc) and interstitial EVT (iEVT), with comparatively little expression across other embryonic and extraembryonic populations (**Figure 5c,d**). Looking only at the original first-trimester placental atlas alone, we noticed a similar pattern, with *COL17A1* expression particularly high in VCTc and iEVT, but markedly lower in the intervening EVT populations. Within the column-associated population, its expression overlapped extensively with *CLDN6* (**Figure 5e**). We then confirmed the stromal-induced response at the protein level. Flow cytometry revealed a marked increase in COL17+ TB following co-culture (**Figure 5f**). Immunostaining independently showed broad COL17 induction throughout the co-cultured TB layer (**Figure 5g**). In 3D assembloids, COL17 was prominent in TB immediately adjacent to the FOXF1+/VIM+ stromal core and overlapped extensively with CLDN6+ cells (**Figure 5h,i**, see a gallery of images in **Supplementary Figure 6**). These observations linked the stromal-induced anchorage program to the column-associated TB population and the newly established stromal-epithelial interface.

To test whether COL17A1 functionally contributes to this response, we used inducible CRISPRi to repress *COL17A1* in TB, initiating knockdown from 6 days of TB induction, prior to initiating the co-culture. The mesodermal compartment did not contain the KD guides and was thus not genetically perturbed (**Figure 5j**). After ten days, we separately recovered TB for bulk RNA-seq. *COL17A1* was the most strongly downregulated gene, accompanied by reduced expression of *LAMA3*, *LAMB3* and *LAMC2*, encoding the three chains of laminin-332 (**Figure 5k**). Interestingly, at the same time, genes associated with differentiated TB states increased, including the EVT marker *HLA-G* and syncytial-associated genes such as *GCM1* and several pregnancy-specific glycoproteins.

To determine whether these changes reflected a coordinated shift in TB differentiation, we defined gene programs for VCT/column, syncytial TB (SCT), early EVT and later EVT using the first-trimester placental reference (**Methods**). *COL17A1* knockdown significantly increased both SCT and early EVT programs, whereas the later EVT program decreased (**Figure 5l**). Consistent with the increased early EVT response, a recently published invasiveness-associated transcriptional score^30^ also increased significantly following knockdown (**Figure 5m**). Notably, the contradictory responses of early and later EVT programs were consistent with the developmental distribution of *COL17A1*, with low expression in early EVT and high expression in iEVT. Our findings thus suggest a stage-dependent role for collagen XVII in TB differentiation, restraining early differentiation programs while supporting the later EVT program.

## Discussion

The primary-to-secondary villus transition offers a compelling example of stromal regulation of epithelial fate, as an actively differentiating TB epithelium acquires a new stromal interface within days. Stromal support of epithelial progenitor proliferation and self-renewal is well established^22^, but our findings reveal a fate-instructive role: chorionic mesoderm promotes a column-associated TB program while inducing a coordinated epithelial response involving basement membrane and anchorage machinery. These observations suggest that stromal recruitment helps to establish a progenitor niche by directing the epithelium to remodel its own basal interface.

The relationship between stromal recruitment and basement membrane organization has long been suggested by placental histology. Korhonen and Virtanen observed laminin deposition at the epithelial-mesenchymal interface of developing villi, but not in TB sprouts lacking a mesenchymal core, and found laminin α1 selectively enriched beneath TB columns and islands^31^. Integrin switching during EVT differentiation further established the importance of cell-matrix interactions in the TB hierarchy^32^. We directly demonstrate that chorionic mesoderm induces a coordinated basement membrane and anchorage program within the TB epithelium itself. Among the most strongly induced components is collagen XVII, which was previously confirmed to be specifically expressed at the base of anchoring columns (and in some EVTs) by Moffet and colleagues^3^. Collagen XVII is known to interact with laminin-332 to mediate epithelial attachment. The coordinated reduction of *LAMA3*, *LAMB3* and *LAMC2* following *COL17A1* repression further suggests that epithelial anchorage and matrix organization are functionally connected, potentially coupling the formation of the stromal-epithelial interface to the regulation of TB fate.

In the epidermis, differential collagen XVII expression regulates competition among basal stem cells, favoring the retention of collagen XVII-high populations within the progenitor compartment^33^. In transformed epithelia, collagen XVII also supports multilayering by promoting the survival of cells displaced from the basal layer^34^. Other studies have implicated proteolytic processing of collagen XVII in carcinoma invasion^35^, while an extracellular collagen XVII fragment was shown to promote migration of HTR-8/SVneo TB cells^36^. These observations suggest that collagen XVII can influence cell behavior beyond its structural role in epithelial adhesion, with potentially distinct functions in progenitor maintenance and the behavior of cells leaving the basal compartment.

This functional versatility is particularly intriguing given the discontinuous distribution of *COL17A1* along the TB differentiation hierarchy. Its expression is enriched in VCTc and iEVT, but substantially lower in the intervening early EVT state. Correspondingly, *COL17A1* knockdown increased early EVT and syncytial programs while reducing the later EVT program, suggesting distinct requirements at different stages of differentiation. One possibility is that reduced collagen XVII facilitates departure from the proximal column niche, whereas renewed expression in iEVT supports subsequent interactions with the uterine extracellular matrix. Proteolytic shedding may further diversify these functions. ADAM proteases release the extracellular domain of collagen XVII^37^, while matrix composition influences its shedding and extracellular incorporation^38^. Studies in carcinoma cells have also demonstrated distinct effects of the released extracellular and membrane-associated fragments^35^. Although the relevance of this processing to TB remains unresolved, stage-dependent expression and cleavage could together regulate the changing requirements for epithelial attachment and migration along the VCT-to-EVT trajectory.

More broadly, the assembloid model of the secondary chorion we developed here will enable to investigate more complex mechanisms of early placenta development. The modular nature of the system enables experimental control over stromal identity, developmental stage and relative tissue abundance, while allowing genetic perturbations to be restricted to either compartment. These capabilities open several directions for studying early placental development, from how regional mesodermal populations regulate the TB progenitor hierarchy to how stromal maturation, vascularization and basement membrane organization are coordinated during villous development. Incorporation of uterine tissues could further extend the model toward anchoring-column formation and invasion, as well as investigating disorders affecting the stromal-epithelial interface. *Pemphigoid gestationis*, in which antibodies against collagen XVII are associated with placental basement membrane abnormalities and adverse pregnancy outcomes^36,39^, provides one such example. Although the present system does not yet reconstruct a mature anchoring column or its uterine interface, the assembloid and accompanying embryonic-fetal reference together provide a framework for investigating how tissue-specific stromal interactions direct epithelial development. More broadly, our work establishes an experimental means to study and sheds new light on how the arrival of a new stromal compartment reorganizes the fate and architecture of an already differentiating human epithelium.

## Methods

### Ethics statement

The work reported here received approval from the Columbia University Human Embryonic and Human Pluripotent Stem Cell Research Committee (protocol #2021-2), which reviews protocols prospectively and on an ongoing basis. This paper only employs directed differentiation techniques and aligns with the 2025 ISSCR Guidelines for Stem Cell Research and Clinical Translation.

### Cell culture

RUES2 and H1 hPS cell lines were cultured on tissue culture plates coated with Culturex at 1:100 dilution in DMEM (Cytiva). Cells were maintained in mTeSR Plus medium (STEMCELL Technologies) and incubated at 37 °C in a humidified incubator at atmospheric O_2_ and 5% CO_2_. Medium was changed daily. Cells were passaged every 3-4 days using Gentle Cell Dissociation Reagent (STEMCELL Technologies) following a PBS–/– (Cytiva) wash. 10 µM of ROCK inhibitor Y-27632 (Selleck Chemicals) was added during passaging and maintained for the first 24 hours. Cells were not cultured past passage 80 and were routinely screened for mycoplasma contamination and confirmed to be free of infection.

### Transient naïve resetting

Transient naïve resetting followed our published protocol^8^. Cultrex-coated six-well plates were seeded with primed hPS cells (at 25-50×10^3^ per cm^2^) in mTeSR Plus containing 10 µM Y-27632. Following overnight attachment, cultures received HENSM supplemented with 0.5 µM GSK-3484862 and 50 nM DZNep for five days. This condition was designated tHENSM+2i. Medium was renewed daily, and resetting was performed at 37 °C with 5% CO₂ and 7% O₂.

Medium composition, basal medium: 1:1 mixture of Neurobasal(Gibco):DMEM/F12 without HEPES and L-glutamine (Corning), supplemented with: 1× GlutaMAX (Gibco), 1× MEM non-essential amino acids (Gibco), 1× ITS (Sigma-Aldrich), 1× B27 without vitamin A (Gibco), 1× β-mercaptoethanol (Sigma-Aldrich), 1× Antibiotic-Antimycotic (Gibco), 50 µg/mL L-ascorbic acid (Sigma-Aldrich), and 0.2% (v/v) Cultrex (R&D Systems); + HENSM active ingredients (slightly optimized from published composition)^40^: 20 ng/mL rhLIF (Sino Biological), 2 µM XAV939 (Cayman Chemical Company), 1 µM PD0325901 (Cayman Chemical Company), 2 µM Gö6983 (Cayman Chemical Company), 1.2 µM (for RUES2) or 2.4 µM (for H1) CGP77675 (Cayman Chemical Company), 10 ng/mL Activin A (Sino Biological), and 1.2 µM Y-27632); + 2i: 0.5 µM GSK-3484862 (DNMT1 inhibitor, ChemieTek) and 50 nM DZNep (EZH2 inhibitor, Selleck Chemicals).

### Directed differentiation of xEMm

tHENSM+2i cells were dissociated with Accutase and replated (at 30-35×10^3^ per cm^2^) on Cultrex-coated tissue culture dishes and treated with basal medium (see above) supplemented with 100 ng/mL Activin A (Cayman Chemical Company), 20 ng/mL BMP2 (Sino Biological), 10 ng/mL LIF (Sino Biological), 3 µM CHIR99021 (STEMCELL Technologies), and 10 µM Y-27632 for one day, followed by basal medium supplemented with 1 µM A83-01, 20 ng/mL BMP2, 10 ng/mL LIF and 3 µM CHIR99021 for another five days. On day 6, cells were passaged and replated (at 30-35×10^3^ per cm^2^) into a fresh Cultrex-coated tissue culture dish and cultured in basal medium supplemented with A83-01 (Cayman Chemical Company), BMP2, LIF and CHIR99021 until day 12. Protocol optimization tested a CHIR99021 series of 0.5, 1, 3, 5, 7 and 10 µM and individual removal of BMP2, CHIR99021, Activin A or A83-01. Culture was maintained under 5% CO_2_ and 7% O_2_. Medium was replaced daily throughout the differentiation.

### TB differentiation

tHENSM+2i cells were dissociated with Accutase and replated (at 60-80×10^3^ per cm^2^) on Cultrex-coated tissue culture dishes in basal medium (see above) supplemented with 3 µM TDI-011536 (MedChem Express) and 1 µM A83-01. 10 µM Y-27632 was supplied during the first 24 h after replating. On day 8, cells were passaged and replated (at 100-120×10^3^ per cm^2^) into a fresh Cultrex-coated tissue culture dish and cultured in basal medium supplemented with 3 µM TDI-011536 and 1 µM A83-01 until day 12. Culture was maintained under 5% CO_2_ and 7% O_2_. Medium was replaced daily throughout the differentiation.

### Generation of three-dimensional chorion assembloids

Independently differentiated xEMm and TB cells were combined by sequential aggregation. Day-12 xEMm was seeded into AggreWell 400 plates (STEMCELL Technologies), pretreated with aAnti-Adherence Rinsing Solution (STEMCELL Technologies) at a density of 100 cells per microwell in aggregation medium: basal medium (see above) supplemented with 50 nM Chroman 1, 5 µM Emricasan, 1x Polyamine, and 0.7 µM Trans-ISRIB (CEPT)^41^ and 0.5% Matrigel. The plate was centrifuged at 100g for 3 min to enhance aggregation before incubation. After 24 h, xEMm aggregates were collected and mixed with day-12 TB at a density of 500 cells per microwell (i.e. 600×10^3^ per well). The two populations were seeded into a fresh well of AggreWell 400 plates and centrifuged at 100g for 3 min and allowed to co-aggregate for a further 24 h. The aggregated structures were then collected and transferred to a six-well plate pretreated with Anti-Adherence Rinsing Solution. Aggregates were maintained in basal medium supplemented with 20% Fetal Bovine Serum (Gibco) and 0.5 µM A83-01, 2 µM CHIR99021 and 50 ng/mL EGF (Sino Biological), 10 nM β-estradiol (Sigma Aldrich) and 1 µM progesterone (Sigma Aldrich) in suspension on an orbital shaker at 80 rpm for at least five days at 37 °C under 5% CO_2_ and 7% O_2_. Medium was replaced every alternate day.

For comparison, the previously reported early chorion model was generated according to Zhang et al.^8^ Briefly, day-12 TB cells were seeded into AggreWell 400 plates pretreated with Anti-Adherence Rinsing Solution at a density of 400-500 cells per microwell and centrifuged at 100g for 3 min. After 24 h, the aggregated TB cells were collected and transferred to suspension culture (see above) and assessed at a matched TB differentiation stage.

### Compartmentalized TB-xEMm co-culture and dissociation

Polycarbonate inserts (12 mm, 0.4 µM pore size; Corning) were coated with Cultrex at 1:100 dilution in DMEM (Cytiva) overnight. The inserts were inverted on a 150 mm culture dish and day-12 xEMm was seeded (at 40-50×10^4^ per insert) onto the underside of the membrane in basal medium (see above) supplemented with CEPT. Cells were allowed to attach overnight in an incubator at 37 °C under 5% CO_2_ and 7% O_2_. Inserts were then returned to the upright position in a twelve-well plate. Day-12 TB was seeded at 60-70×10^4^ per insert onto the upper surface of the insert, cultured in basal medium supplemented with CEPT cocktail. After 24 h, medium was switched to basal medium containing 20% Knockout Serum Replacement (Gibco), 10 nM β-estradiol and 1 µM progesterone on both upper and lower side of the insert. The cocultures and the monocultures were maintained for 10 days at 37 °C under 5% CO_2_ and 7% O_2._ Medium was replaced daily throughout the culture.

For separate recovery of the two compartments, cultures were washed and treated with TrypLE for 20-30 min at 37 °C and cells from the upper and lower membrane surfaces were collected separately. The dissociated TB were first collected from the upper surface followed by collecting the xEMm from the bottom side of insert. The collection of the cells was done carefully without puncturing the membrane of the inserts.

### Generation of RUES2-H2B-iRFP line

To generate a constitutively expressed nuclear fluorescent reporter, RUES2 transfected with the ePB-Bsd-CAG-H2B-iRFP713 plasmid, a generous gift of the Brivanlou laboratory (The Rockefeller University) together with a piggyBac transposase expression plasmid using Lipofectamine Stem Transfection Reagent (Thermo Fisher Scientific). Transfected cells were selected with 10 µg/ml Blasticidin (Invivogen) for 7 days. Clonal cell lines were subsequently generated by seeding 100 cells per 60-mm tissue culture dish in mTeSR supplemented with CloneR2 (STEMCELL Technologies). Individual fluorescent colonies were manually isolated and expanded, and clones exhibiting uniform nuclear fluorescence were selected for subsequent experiments.

### Generation of H1-GAPDH-CRISPRi line

To engineer the H1-CRIPSRi cell line, a P2A-MeCP2-ZIM3-CRISPRi-SD40-P2A-GFP cassette was knocked into the endogenous GAPDH locus of H1 human embryonic stem cells via CRISPR-mediated homology-directed repair, using a donor plasmid containing GAPDH homology arms. Since the insertion cargo itself contains a SpCas9, we used preassembled SpCas9 nuclease ribonucleoprotein (RNPs) with a custom GAPDH targeting sgRNA (IDT) (TCTAGGTATGACAACGAATT), and then the RNP complex was simultaneously transfected with the GAPDH-P2A-MeCP2-ZIM3-CRISPRi-SD40-P2A-GFP plasmid into the H1 stem cell line using Lipofectamine Stem Transfection Reagent (Thermo Fisher Scientific STEM00001). The line was grown out for seven days to dilute the unintegrated plasmid and allow marker protein expression, and then successful clones were isolated through FACS sorting of top GFP+ clones into a 96 well plate. Top performing KD lines were identified by lentiviral infection with pCRISPRia-v2 (Addgene #84832) containing a CRISPRi sgRNA sequence targeting CD81 (GAGAGCGAGCGCGCAACGGG) linked to EF1a-BFP. KD was calculated through flow cytometry after APC-CD81 live cell staining (BioLegend, 349509), compared APC-CD81 levels in BFP+ and BFP- cells.

The CRISPRi expression in the H1-GAPDH-CRISPRi line is controlled though the SD40 degron system^42^. During regular maintenance and prior to CRISPRi induction, cells were maintained in 10µM PT-179 (Selleck Chemicals, E1937), which keeps CRISPRi machinery in an off state

### *COL17A1* repression

COL17A1 was targeted by cloning a CRISPRi sgRNA sequence from the Dolcetto Library A into the CROP-seq-opti plasmid (Addgene # 106280)^43,44^. Targeting oligonucleotides were synthesized by IDT. Forward (caccgTAACACACCTTGGCTGGGTC) and reverse (aaacGACCCAGCCAAGGTGTGTTAc) oligonucleotides were phosphorylated and annealed using T4 polynucleotide kinase (NEB) to generate an oligoduplex with overhangs compatible with the digested CROPseq backbone. 5 µg of CROPseq-Guide-Puro was digested with BsmBI-v2 and dephosphorylated with Antarctic Phosphatase (NEB), resolved on a 2% agarose gel, and purified using the Monarch DNA Gel Extraction Kit (NEB). DNA purity and concentration were assessed using a NanoDrop One spectrophotometer (Thermo Fisher Scientific). The oligoduplex was ligated into the backbone using T4 DNA Ligase (NEB), transformed into NEB 5-alpha competent E. coli, and clones were confirmed by Sanger sequencing (GENEWIZ). The completed sgRNA plasmids were packaged into lentivirus by simultaneous transfection with pMD2.G (Addgene #12259) and psPAX2 (Addgene #12260) into HEK293T cells using Mirus TransIT-293 transfection reagent. The viral media was collected after 72 hours and filtered with a 0.45 µm syringe filter before infecting into the H1-GAPDH-CRISPRi line. Clones were selected with 1 µg/ml puromycin for 3 days.

To induce repression H1-GAPDH-CRISPRi-COL17A1 was differentiated toward TB as described above supplemented with 10µM PT-179. PT-179 was removed on day 6 and the rest of the experiment performed as described in the main text.

### Immunocytochemistry

Immunostaining was performed following standard protocols. Briefly, cultures were fixed in 4% paraformaldehyde (in PBS+/+) for 30 min at room temperature, then permeabilized and blocked for 2 h in 2% BSA and 0.1% Triton X-100 prepared in PBS+/+. Primary antibodies were diluted in blocking buffer and incubated with samples overnight at 4°C. The following day, samples were washed three times with 0.1% Triton X-100 in PBS+/+, then incubated for 2 h at room temperature in the dark with fluorophore-conjugated secondary antibodies and DAPI (Thermo Scentific) or Hoechst 33342 (ApexBio), also diluted in blocking buffer. Coverslips were washed again and mounted using Fluoromount-G (SouthernBiotech), then sealed with nail polish. For 3D models, staining was carried out in suspension in 1.5 mL Eppendorf tubes using the same protocol with an additional permeabilization step using 0.3% Triton X-100 for 30 min before blocking. After staining, organoids were transferred to imaging multi-well dishes.

### Microscopy imaging

Epifluorescence and confocal microscopy imaging was performed using a Leica Stellaris microscope with either a 20× dry or 25× water-immersion objective. Image processing and rendering were performed using Fiji (ImageJ) or Leica LAS X.

### Flow Cytometry

Cells were digested into single cells using Accutase or TrypLE, washed with FACS buffer (2% FBS and 10 µM Y-27632 in DMEM/F12) then resuspended in FACS buffer with primary antibodies for 1h on ice. After washing, cells were incubated with secondary antibodies and Hoechst 33342 (Apex Bio) or eFluor 780 (eBioscience) for 30 minutes on ice. The samples were washed, filtered through 40 µm cell strainers, and analyzed using an Agilent NovoCyte Penteon. Data were processed using FlowJo software.

### RT-qPCR

Total RNA was extracted using the Quick-RNA Miniprep Kit (Zymo Research) following the manufacturer’s protocol. First-strand cDNA was synthesized from 500 ng of RNA using All-In-One 5× RT MasterMix with gDNA removal (ABM) according to the manufacturer’s instructions. The resulting cDNA was diluted 2.5-fold in nuclease-free water. RT-qPCR was performed on a Bio-Rad CFX96 Real-Time PCR Detection System using either SsoAdvanced Universal SYBR Green Supermix (Bio-Rad) or 2X Universal SYBR Green Fast qPCR Mix (Abclonal), following manufacturer’s protocols. Samples were run in three technical and three biological replicates. Gene expression levels were normalized to GAPDH as an endogenous control and reported as ΔΔCq.

### Bulk RNA sequencing and read processing

Cultures in filters were dissociated by incubating for 20-30 min with TrypLE at 37 °C, collecting top and bottom compartments separately. Cell pellets were resuspended in 50 µl of 1x DNA/RNA Shield (Zymo Research) and submitted to Plasmidsaurus for RNA extraction, library preparation and sequencing. According to Plasmidsaurus, total RNA was extracted using a bead-based method and quantified fluorometrically. Stranded 3′-end libraries were prepared by poly(dT)VN-primed reverse transcription with unique molecular identifier (UMI) incorporation, second-strand synthesis, tagmentation and indexed amplification, and sequenced on an Illumina NovaSeq X Plus. Reads were quality-filtered and trimmed with fastp v0.24.0, aligned to the human GRCh38 reference using STAR v2.7.11, and deduplicated using UMICollapse v1.1.0. Gene-level counts were generated with featureCounts (Subread v2.1.1) using Ensembl release 114 annotations, strand-specific counting and fractional assignment of multimapping reads. Exons and 3′ untranslated regions were grouped by gene_id.

### Differential expression in bulk RNA-seq

Raw protein-coding gene counts were analyzed using edgeR v4.4.2. Low-expression genes were removed independently for each comparison using filterByExpr, followed by trimmed mean of M-values (TMM) normalization. Unpaired negative-binomial models included condition only, with robust dispersion estimation and robust quasi-likelihood fitting. Differential expression was assessed using quasi-likelihood F-tests. P values were adjusted using the Benjamini-Hochberg procedure across all tested genes within each comparison; FDR < 0.05 defined significance.

### Reference-derived TB gene programs

TB gene programs were defined independently of the bulk response using fetal cells from the expanded first-trimester placental atlas of Arutyunyan et al. (2023)^24^. Raw counts were summed within each donor, dataset, sequencing technology and reference cell group to form pseudobulks. Pseudobulks containing fewer than five cells and donor/dataset/technology blocks represented by fewer than two groups were excluded. After filterByExpr filtering and TMM normalization, group expression was estimated using voom-weighted linear models in limma v3.62.2, including group and donor/dataset/technology block terms.

For co-culture versus monoculture, reference groups comprised proliferative VCT (VCT_p), column-associated VCT (VCT_CCC), EVT-1, EVT-2 and pooled fusing VCT/SCT. Fitted group expression was evaluated at a common block background, weighting donors equally and dividing each donor’s weight equally among its blocks. Fitted log_2_CPM values were converted to ln(1 + CPM⁄100). Eligible genes had maximum adjusted expression > 0.25, maximal expression in the target group and a peak z-score > 0.85, calculated using the sample standard deviation across comparison groups. Genes were ranked by decreasing peak z-score, then decreasing maximum expression and gene symbol; with the top 50 defining each program.

For the COL17A1 KD versus WT comparison, reference groups comprised VCT/column (VCT, VCT_p and VCT_CCC), early EVT (EVT-1), later EVT (EVT-2 and iEVT), and syncytial TB (fusing VCT and SCT). Each target group was compared separately with the other three groups using robust empirical Bayes moderation. The largest of the three one-sided P values defined an intersection-union test, followed by Benjamini-Hochberg adjustment across reference genes within each target group. Genes with higher expression in every contrast and FDR < 0.05 were ranked by decreasing minimum pairwise moderated t-statistic, then decreasing minimum pairwise log₂ fold change and gene symbol. The top 50 defined each program.

For bulk analysis, reference signatures were intersected with protein-coding genes retained by the corresponding expression filter. Co-culture program effects were summarized as the mean edgeR-estimated log_2_ fold change across retained signature genes. Competitive enrichment was assessed using CAMERA on voom-transformed counts with the condition design and an intergene correlation of 0.01. P values were Benjamini-Hochberg-adjusted across the four programs. For KD programs, each retained gene’s TMM-normalized log_2_ CPM (prior count = 1) was standardized across the four samples using the sample standard deviation. Sample scores were the unweighted mean of signature-gene z-scores, and bars show the difference between mean KD and WT scores. Coordinated regulation was tested using ROAST on voom-transformed counts, with the mean gene-set statistic and 99,999 rotations. Two-sided P values were Benjamini-Hochberg-adjusted across the four programs^45^.

### Extracellular matrix and basal-anchorage enrichment

Nine gene categories were examined. Collagens, proteoglycans, ECM regulators and ECM-affiliated proteins were taken from the NABA matrisome annotations in MSigDB^46,47^. The laminin category comprised *LAMA1–5*, *LAMB1–4* and *LAMC1–3*. Other basement-membrane genes were defined by removing laminins from the NABA basement-membrane set; other ECM glycoproteins were defined by removing laminins and remaining basement-membrane genes from the NABA glycoprotein set. Integrin receptors comprised the 18 α-subunit and eight β-subunit genes. The hemidesmosome category contained the 11 genes in Reactome Type I hemidesmosome assembly, R-HSA-446107 (ref^48^).

Genes retained in the TB co-culture differential-expression analysis were ranked by sign(log_2_ fold change) x 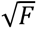, where *F* denotes the edgeR quasi-likelihood *F*-statistic. Preranked enrichment was evaluated using fgseaMultilevel in fgsea v1.32.2 (ref^49,50^), retaining categories with 3-1,000 tested genes and using 100,000 permutations for the initial *P*-value estimation. The reported normalized enrichment score indicates the direction and relative magnitude of enrichment, with positive values corresponding to higher expression in co-culture. Benjamini-Hochberg adjustment was applied across the nine categories.

### Invasion-associated transcriptional score

An invasion-associated transcriptional score was adapted from the published signed coefficients of Wang et al. (2026; Supplementary Table 8e)^30^. COL17A1 was excluded before scoring. 41 genes remained after expression filtering. TMM-normalized log_2_ CPM values (prior count = 1) were standardized gene-wise across the four biological samples using the population standard deviation. Each sample’s score was the coefficient-weighted sum of standardized expression divided by the sum of absolute coefficients of the retained genes. Coordinated regulation was tested using signed ROAST on voom-transformed counts, with the published coefficient weights, the mean gene-set statistic and 99,999 rotations. Two-sided P values were Benjamini-Hochberg-adjusted across the full and COL17A1-omitted signatures; the COL17A1-omitted score is shown in the figure.

### Single-cell RNA sequencing, data processing, and analysis

Cells were harvested on days 6 and 12 of xEMm treatment. Cultures were washed with PBS, incubated with Accutase at 37 °C for 5-15 minutes, and gently triturated to obtain a single-cell suspension. Dissociation was monitored under the microscope to ensure minimal clumping, and filtered suspensions through a 40 µm strainer to remove residual aggregates. Cells were manually counted. Single-cell RNA-sequencing libraries were generated using the Chromium Next GEM Single Cell 3’ Reagent Kit v3.1 (10x Genomics) according to the manufacturer’s instructions. Library quality and fragment size were assessed using an Agilent 2100 Bioanalyzer and Qubit fluorometer (Thermo Fisher). Equimolar libraries were pooled and sequenced on an Illumina NovaSeq 6000 platform to generate paired-end 150 bp reads at an average depth of ∼30,000 reads per cell.

*Cell Ranger Count* v8.0.1 (10x Genomics) was used to align reads to the human reference genome GRCh38 using default parameters. Droplets were evaluated with *valiDrops* (v1.0)^51^, barcodes passing quality control and labeled as live were retained. We then quantified multiple QC features for each cell, including total detected genes (nFeature_RNA), UMI counts (nCount_RNA), mitochondrial transcript percentage, ribosomal transcript percentage, transcript complexity (log10GenesPerUMI), and a Gini coefficient of expression distribution. Transcript complexity was calculated as log₁₀(nFeature_RNA)/log₁₀(nCount_RNA), and Gini coefficients were calculated over nonzero counts. Thresholds for filtering were defined adaptively using ±3 median absolute deviations from the dataset median for detected genes and UMI counts, with upper cutoffs applied to mitochondrial and Gini values and lower cutoffs applied to complexity. Cells outside these thresholds were removed. Doublets were identified with *scDblFinder* and only singlets were retained.

For joint analysis of days 6 and 12, datasets were restricted to shared genes. Size factors were estimated separately using *scran*’s pooling-based normalization (*quickCluster*, minimum cluster size of 30; *computeSumFactors*), followed by log-normalization with *logNormCounts* and normalization across datasets with *multiBatchNorm*. Highly variable features were identified using *modelGeneVar* and *combineVar*, selecting up to 3,000 features with *getTopHVGs* before excluding genes beginning with *MT-*, *RPL*, or *LINC*. Dimensionality reduction and dataset integration were performed with *fastMNN* using 50 nearest neighbors and 50 corrected dimensions. Neighborhood graphs were constructed using these corrected dimensions (*FindNeighbors*, k.param = 30). Cells were clustered using the Leiden algorithm at resolution of 0.3 (*FindClusters*), and low-dimensional embeddings were generated with UMAP (n.neighbors = 30, min.dist = 0.15, spread = 3, n.components = 3). Cluster markers were identified from log-normalized RNA expression using *FindAllMarkers* with the Wilcoxon rank-sum test, only.pos = TRUE, min.pct = 0.25, and logfc.threshold = 0.25. Dot plots show scaled average expression and the percentage of cells expressing each gene within each cluster.

### Curation of published single-cell datasets

The embryo-fetal reference was assembled by extending the published integrated human embryo map of Zhao et al.^23^, which comprises five early embryonic and an CS7 dataset^52–57^, retaining the reprocessed cells and count matrices. The reference was extended with: (i) spatial transcriptomic profiles from a CS8 human embryo^15^ (HRA005567); (ii) placental single-cell RNA-seq profiles from 4-10 postconception weeks^24,25^ (E-MTAB-6701); (iii) placental single-nucleus RNA-seq profiles from 8-9 PCW^24,25^ (E-MTAB-12421); (iv) human amnion single-cell RNA-seq profiles from CS16, CS17, CS19 and CS22^26^ (GSE260715); (v) human yolk-sac single-cell RNA-seq profiles from CS10 and CS11^27^ (GSE144024); and (vi) amnion and extraembryonic mesenchyme cells from E10, E12, and E14 in vitro-cultured cynomolgus embryos^28^ (GSE148683). Placental counts and annotations were obtained from the published maternal-fetal interface atlas^24^, and the yolk-sac counts and annotations were obtained from the published yolk sac atlas^58^.

The CS8 embryo, placental single-cell RNA-seq and yolk-sac datasets were reduced by Milo-informed downsampling using refined neighborhoods^59^. Highly variable genes were selected from log-normalized expression using modelGeneVar and getTopHVGs. Selected profiles were normalized using computeSumFactors and logNormCounts. For the CS8 embryo, Milo-informed downsampling was performed twice, a first pass used 4,000 highly variable genes, 50 principal components, *k* = 30 and *d* = 50, and refined neighborhood selection with prop = 0.35. This selected 6,014 profiles from the 38,562 source profiles. Following normalization, a second pass reselected 4,000 variable genes and used 30 principal components, *k* = 20, *d* = 30 and prop = 0.4. It resulted in 1,088 profiles.

The placental single-cell RNA-seq dataset was restricted to cells assigned fetal origin. VCT cells were randomly downsampled to 3,000 to increase representation of less abundant cell types. Milo-informed downsampling used 4,000 variable genes, 50 principal components, *k* = 30, *d* = 50 and prop = 0.15. After normalization, cell types represented by fewer than ten selected profiles were excluded, leaving 1,799 cells.

The placental single-nucleus RNA-seq collection (dubbed Ashley collection in the published atlas^24^) was restricted to fetal nuclei annotated as SCT or fusing VCT and only those generated using 10x Genomics 3′ single-nucleus RNA-seq. Nuclei were retained if they expressed at least 1,000 genes and had no more than 20% mitochondrial counts. SCT nuclei were randomly downsampled to 3,000 using proportional allocation across donor and sequencing-library strata, and all 513 eligible fusing nuclei were retained. A common PCA was computed using 4,000 variable genes and 50 principal components. Milo neighborhoods were then constructed separately within each source cell type and donor, using *k* = 5, *d* = 50, prop = 1 and refined sampling. Groups containing six or fewer nuclei were pooled into a single aggregate. Raw counts were summed across the member nuclei of each neighborhood. Proportional sampling across donor and library strata yielded 250 SCT and 50 fusing aggregates.

The CS10 and CS11 yolk-sac dataset comprising 10,669 cells underwent Milo-informed downsampling using 4,000 variable genes, 50 principal components, *k* = 30, *d* = 50 and prop = 0.2. After normalization, cell types represented by fewer than 12 selected profiles were excluded, leaving 1,068 cells.

The amnion dataset was randomly downsampled to 750 cells. The sampled cells comprised 158 CS17 cells generated using 10x Genomics 5′ v2 chemistry and 592 CS16, CS19 and CS22 cells generated using 3′ v3.1 chemistry, which were treated as separate batches in downstream correction.

Cynomolgus cells were restricted to wild-type day-10, day-12 and day-14 embryos and specifically only to the authors’ amnion and extraembryonic mesenchyme annotations. Author-provided SoupX-corrected counts were used. Extraembryonic mesenchyme was randomly downsampled to 250 cells, whereas all 129 amnion cells were retained. Ensembl BioMart orthology was used to associate each cynomolgus gene with one human ortholog. One-to-one relationships were prioritized over one-to-many and many-to-many relationships. Counts assigned to the same human symbol were summed.

All added matrices were aligned to the reference gene universe, with zero counts assigned to absent genes. Random sampling was performed without replacement using fixed random-number states specified in the accompanying code. The curated inputs comprised 8,688 profiles from twelve studies. Processing was performed in R v4.4.1 using miloR v2.2.0, scran v1.34.0 and scuttle v1.16.0.

### Integration of the embryo-fetal reference

Integration followed the manual fastMNN framework of Zhao et al.^23^ The deposited size factors were retained for the original six datasets. For each added dataset, deconvolution size factors were calculated using quickCluster and computeSumFactors, with the random seed set to 1, followed by multiBatchNorm rescaling across the twelve source studies. First-trimester amnion samples were pooled for normalization and shared principal-component analysis, then separated by sequencing chemistry for MNN correction.

The original 4,000 highly variable reference genes were supplemented with variable and lineage-discriminating genes from the added datasets. Seurat FindVariableFeatures identified 3,000 variable genes per dataset. SelectIntegrationFeatures selected 500 candidates across placenta, yolk sac and amnion, followed by 1,500 candidates after including CS8; genes already represented in the reference panel were excluded. Additional genes were selected through comparisons of CS8 amnion and amniotic mesoderm with placental VCT and VCT_CCC, CS7 amnion with placental VCT_CCC, and placental with yolk-sac fibroblasts. The goal here was to separate cell states with very similar transcriptional profiles. Differential expression was assessed using voom-limma, with Benjamini–Hochberg-adjusted *P* < 0.01 and absolute log_2_ fold change > 0.7. The CS8 comparison retained genes enriched in amnion, whereas the other comparisons retained genes differing in either direction. Up to 150 additional genes were retained per comparison. The final panel contained 5,039 distinct genes and was used for integration and query projection.

Log-normalized expression was cosine-normalized over the selected features and centered using a common grand-mean vector calculated from the weighted study means. Each study received a weight of 1, except the placental snRNA-seq dataset, which received a weight of 0.5. Each centered study matrix was multiplied by 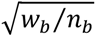, where *w_b_* denotes its study weight and *n_b_* its number of profiles. The scaled matrices were concatenated for exact singular value decomposition, retaining 50 components. The centered, unscaled matrices were then projected onto the shared loadings to obtain profile-level coordinates.

Sequential MNN correction used the early embryonic datasets in the order Yan et al., Meistermann et al., Petropoulos et al., Yanagida et al. and Xiang et al., followed by cynomolgus amnion and extraembryonic mesenchyme, the CS7 human embryo, the CS8 human embryo, first-trimester yolk sac, first-trimester amnion, first-trimester placental scRNA-seq and first-trimester placental snRNA-seq. The amnion dataset was integrated as two consecutive batches: 10x 5′ v2 followed by 10x 3′ v3.1 chemistry.

Sequential MNN correction used *k* = 35 for all batches except placental scRNA-seq (*k* = 20) and placental snRNA-seq (*k* = 80). Correction vectors were smoothed using tricube weighting with the same batch-specific *k* values and ndist = 3.

A two-dimensional UMAP was fitted to the first 35 corrected components using cosine distance, 135 neighbors, min_dist = 0.30 and 500 optimization epochs, using uwot with the random seed set to 10. The display embedding was rotated to position the zygote at the bottom. The normalization and rescaling statistics, ordered feature panel, common centering vector, singular vectors, cumulative MNN correction state, corrected reference coordinates and fitted UMAP transformations were retained for query projection.

### Cell type annotation of the embryo-fetal reference

Original study annotations were harmonized across datasets and used to define eleven broad developmental compartments. Within each compartment, DBSCAN identified regional cores in the integrated UMAP (eps = 0.55, minPts = 25), retaining the largest connected component. Regional assignments were propagated by voting among core-labelled profiles within the 50 nearest UMAP neighbors, requiring ≥60% support among core-labelled neighbors. Profiles below this threshold were assigned to the nearest regional core.

Within each reconciled region, shared-nearest-neighbor graphs were constructed from the first 50 MNN-corrected components using k = 7, followed by Leiden clustering with the constant Potts model objective at resolution 2.5 and random seed 1028. Microclusters received the most frequent harmonized source annotation when it represented at least 50% of their profiles; otherwise, original labels were retained. Mixed microclusters containing small source populations underwent adaptive subclustering across neighborhood sizes and resolutions. Selected refinements improved recovery of source-enriched communities and achieved a mean adjusted Rand index ≥0.75 across additional random seeds.

Spatial cleanup reconciled isolated profiles with their surrounding populations. DBSCAN identified dense resident cores for each annotated population, with reduced minimum core sizes for small populations. Profiles outside their population’s resident region or dense local body were reassigned in spatially connected microcluster units, using votes from their 15 nearest resident-core profiles within the receiving region.

Final annotations incorporated targeted reclustering and source- and marker-guided curation of ambiguous boundaries and small populations. Marker assessment used multiBatchNorm log-normalized expression. Finer expression-state annotations were recorded where supported. Original source labels, final broad and fine annotations, and reassignment provenance were retained, and the complete procedure was recorded in the accompanying reproducible R notebook.

### Projection of query transcriptomes onto the embryo-fetal reference

Query datasets were projected using the framework of Zhao et al.^23^ Raw counts were summed across refined Milo neighborhoods to generate query profiles. Query expression was normalized using computeSumFactors and logNormCounts, rescaled to the reference and cosine-normalized over the integration features. MNN matching was performed against the reference datasets using k = 30. Matching pairs were filtered using Spearman correlations, with cutoffs of 0.6 for the day-6 and day-12 transcriptomes and 0.5 for the published validation datasets. Query profiles were projected onto the reference singular vectors and aligned to the corrected reference space using Gaussian-smoothed, variance-adjusted MNN correction vectors. The first 35 corrected components were transformed using the fitted reference UMAP models to obtain visualization coordinates and the 20-dimensional embedding used for classification.

For the CS6 validation dataset^14^, spatial bins were restricted to tissue interiors before constructing neighborhoods within the published annotations to avoid bins with potentially mixed signatures. Only mesenchymal populations were projected. For the smooth-chorion dataset^29^, fetal trophoblast and mesenchymal cells were retained. Published annotations were used to identify query populations in the projection plots.

### SVM classification of projected transcriptomes

Following the latent-space classification strategy of Zhao et al.^23^, we trained an SVM with a radial basis function kernel on the 20-dimensional UMAP embedding of our extended reference, using the curated cell-type annotations as training labels. Coordinates were standardized to zero mean and unit variance. Model selection used five-fold stratified group cross-validation, with reference microclusters kept within individual folds and standardization fitted within each training fold. Models were ranked by macro-averaged F1 score. The selected SVM used C = 10 and γ = 0.1. Class probabilities were temperature-calibrated using out-of-fold reference predictions, and the final classifier was fitted to the complete reference.

The trained classifier was applied to projected query neighborhoods, with assignments requiring a maximum calibrated probability ≥0.5. Neighborhood labels were propagated to constituent cells by selecting the most frequent assigned label across overlapping neighborhoods. Vote ties were resolved using the highest contributing neighborhood probability. Low-confidence and unresolved assignments were designated “unassigned”. Population proportions were calculated from the propagated labels, counting each original observation once and retaining unassigned observations in the denominator.

## Acknowledgements

We thank E. Mattioli for technical assistance, as well as current and former members of the Simunovic laboratory for expertise and critical feedback. We thank A. Brivanlou (The Rockefeller University) for providing the RUES2 cell lines. We thank B. Corneo, M. Kissner and the staff of the Columbia Stem Cell Initiative Core for expert assistance. The study was supported by the Allen Distinguished Investigator Award (PGAF 202211-13815), Pew Biomedical Scholars Award, and Columbia funds. M.S. is a JAX-NYSCF Robertson Stem Cell Investigator (JAX-NYSCF-R-I80).

## Notes

### Competing Interest Statement

The authors have declared no competing interest.

