## Supplemental Figures for "A stem-cell model of the human secondary chorion reveals stromal regulation of epithelial identity"

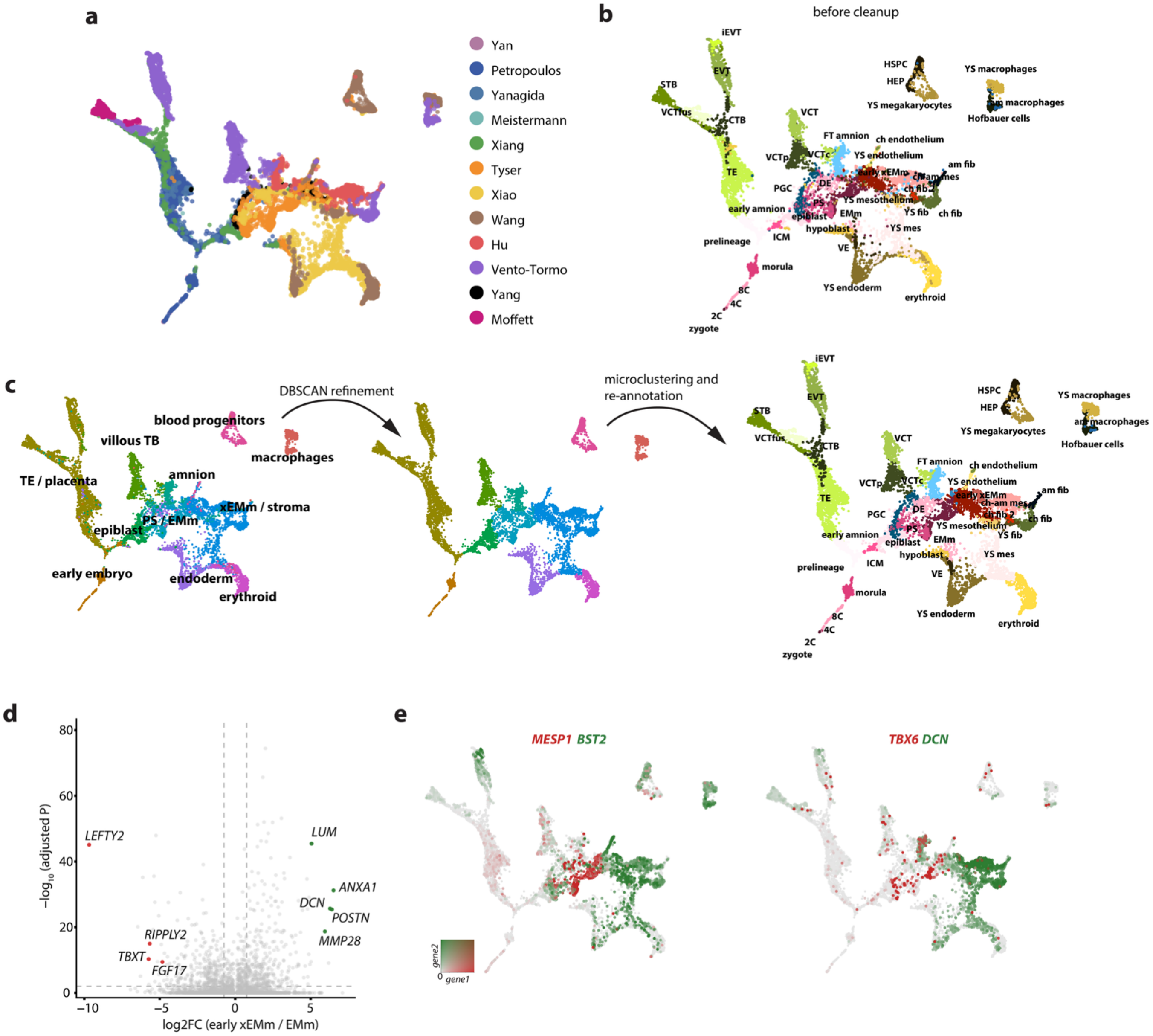


**Supplementary Figure 1 | Annotation and refinement of the integrated embryonic-extraembryonic reference.** (a) Integrated UMAP colored by source dataset. (b) Integrated reference labeled according to the original cell-type annotations from each source study. (c) Annotation-refinement workflow. Original annotations were grouped into broad developmental regions and refined using DBSCAN-based clustering and neighborhood reassignment. The final annotation is shown at right. (d) Differential-expression volcano plot comparing early xEMm and EMm, highlighting representative genes enriched in each population. (e) Additional paired expression overlays of xEMm vs Emm marker genes across the integrated reference. PS, primitive streak; EMm, embryonic mesoderm; xEMm, extraembryonic mesoderm; ch-am mes, chorio-amniotic mesoderm; ch mes, chorionic mesoderm; ch fib, chorionic fibroblasts; am fib, amniotic fibroblasts; YS mes, yolk-sac mesoderm; YS fib, yolk-sac fibroblasts.

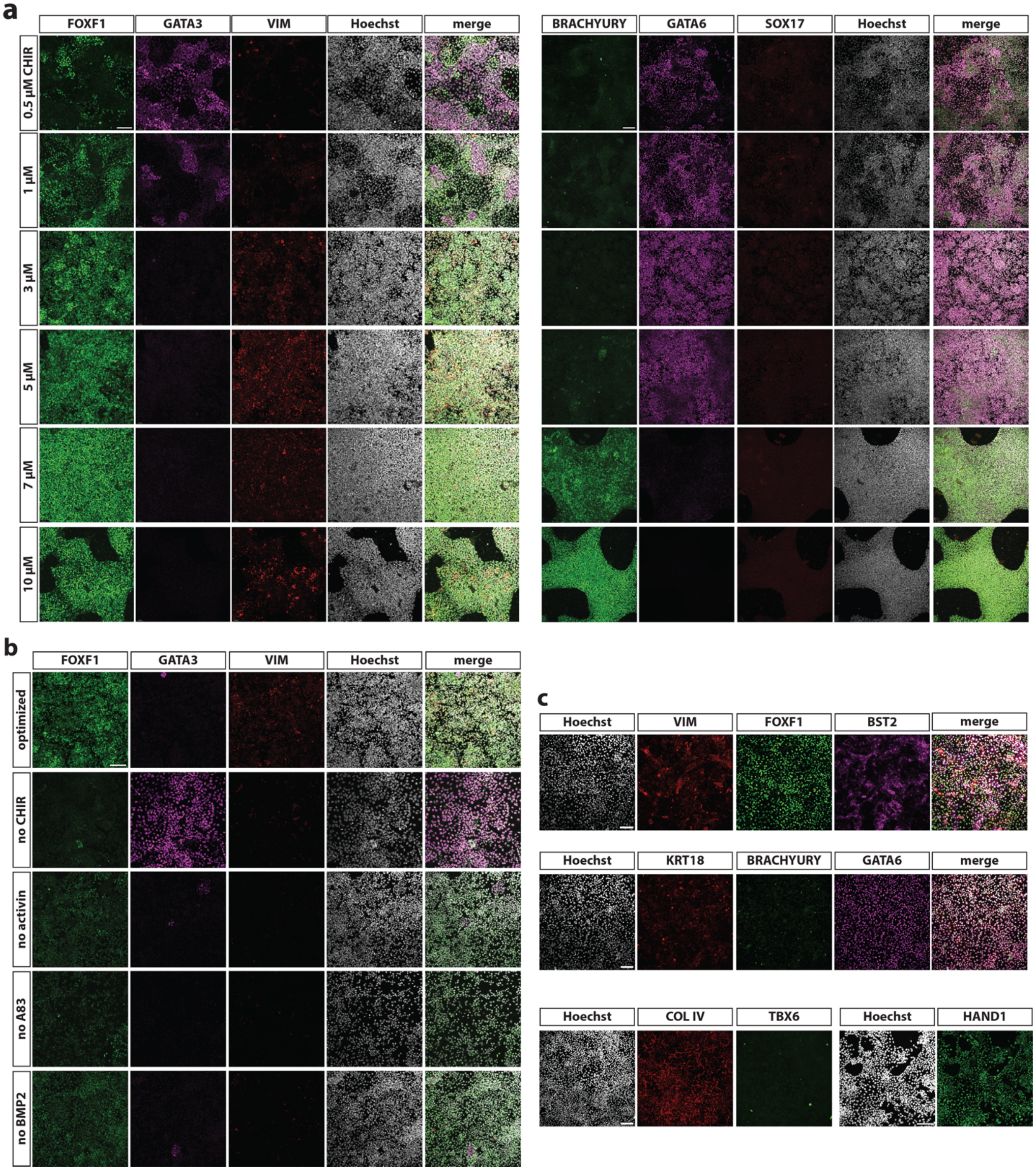



**Supplementary Figure 2 | Signaling optimization and protein-level validation of xEMm differentiation.** (a) Representative IF across the CHIR99021 concentration series corresponding to Fig. 1i. (b) Representative IF following individual omission of CHIR99021, Activin A, A83-01 or BMP2 from the optimized xEMm differentiation protocol, compared with the complete condition. FOXF1, GATA3 and VIM expression was assessed to distinguish mesodermal induction from the emergence of GATA3+ TB populations. (c) Representative IF of optimized xEMm cultures showing expression of collagen IV, FOXF1, BST2 and GATA6 (xEMm markers), with little detectable BRACHYURY. Scale bars, 100 µm.

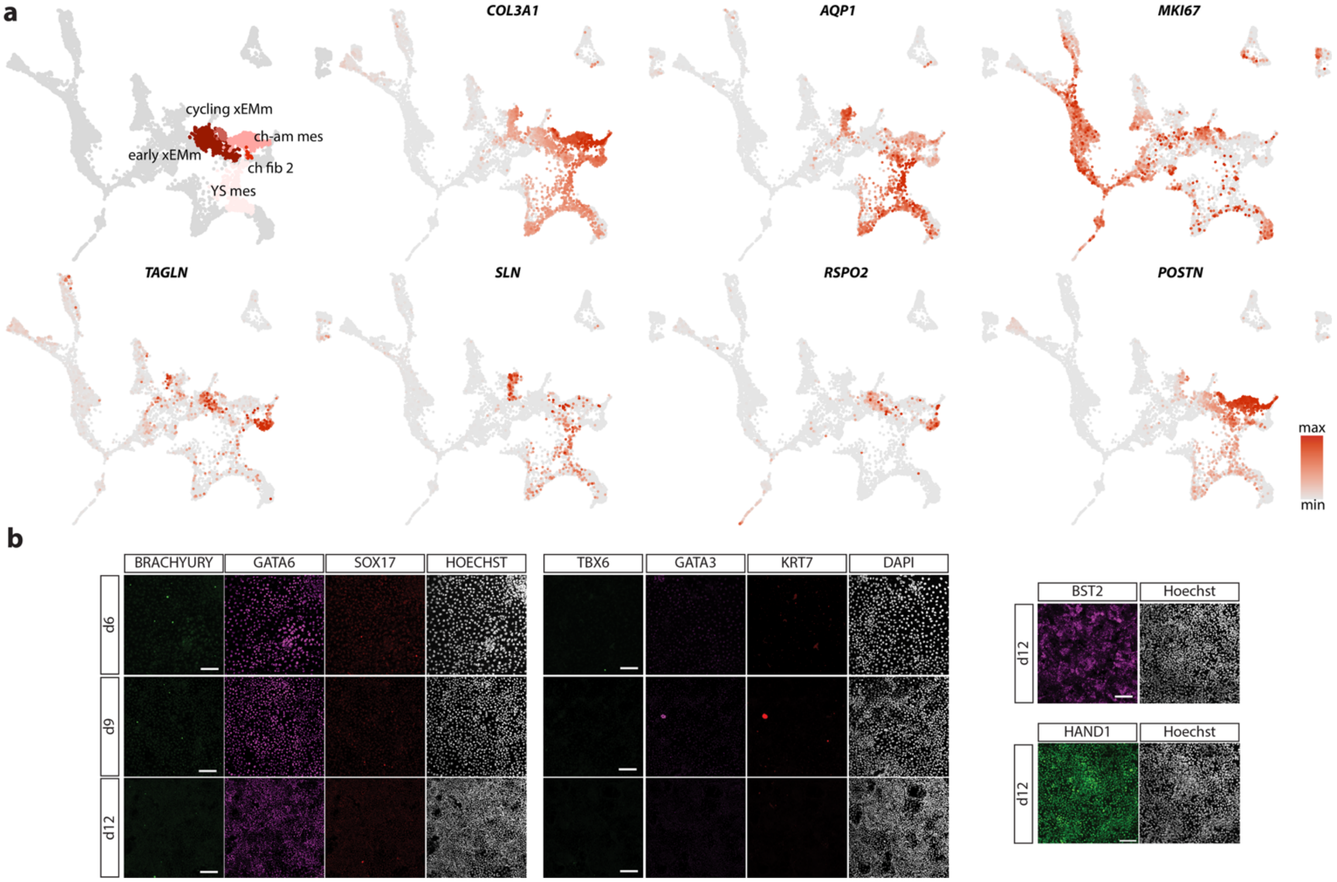



**Supplementary Figure 3 | Reference marker expression and extended validation of xEMm differentiation.** (a) Expression of representative genes identified from the *in vitro* xEMm populations across the integrated embryonic-fetal reference, including *COL3A1*, *AQP1*, *MKI67*, *TAGLN*, *SLN*, *RSPO2* and *POSTN*. Left, annotated xEMm populations within the reference. (b) Representative IF across days 6, 9 and 12 of xEMm differentiation, showing persistent GATA6 expression with little detectable BRACHYURY, SOX17, TBX6, GATA3 or KRT7. Right, BST2 and HAND1 expression in day-12 xEMm cultures. Scale bars, 100 μm.

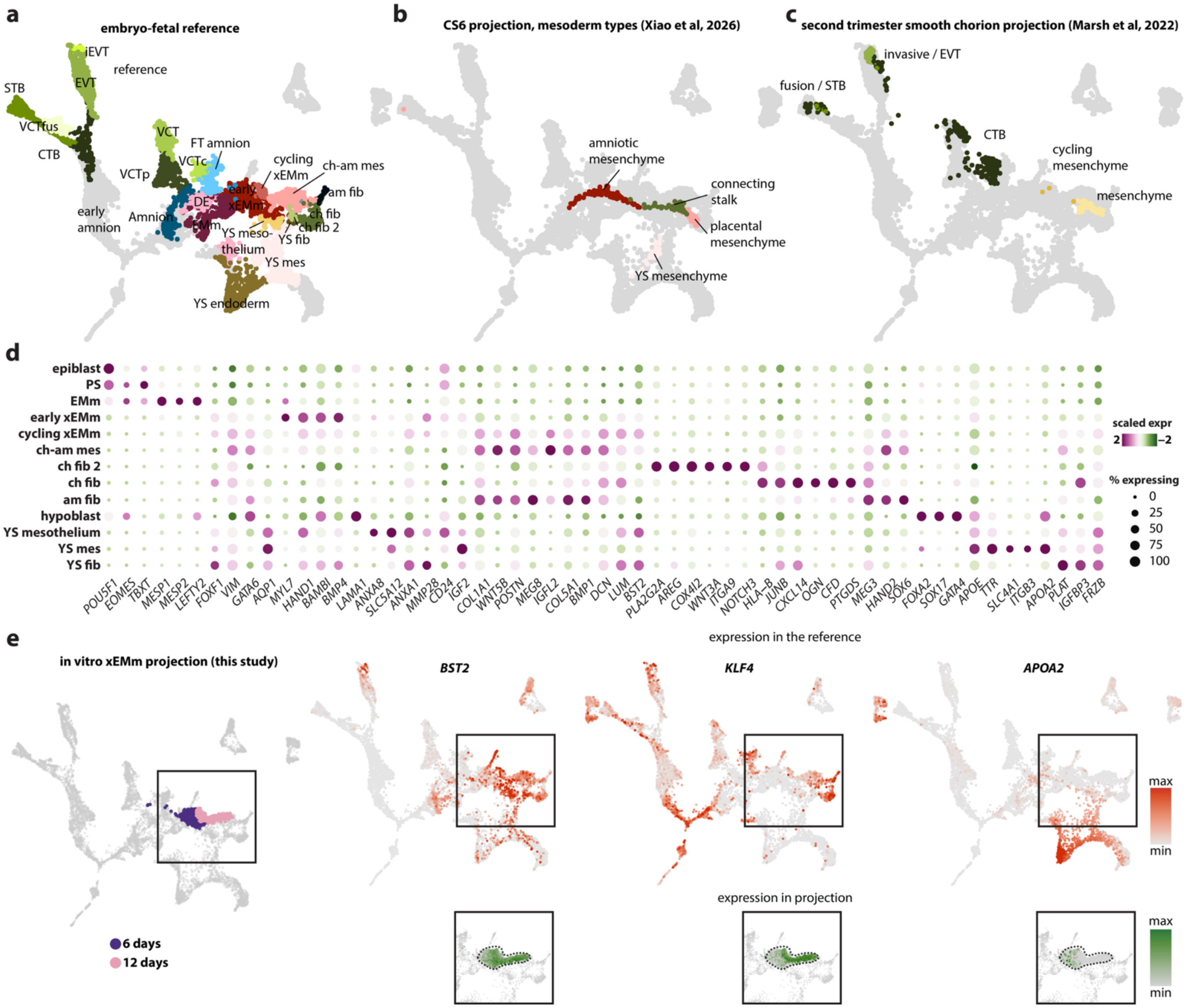


**Supplementary Figure 4 | Independent benchmarking of the embryonic-fetal reference and regional stage matching of xEMm.** (a) Annotated integrated embryonic-fetal reference highlighting major embryonic and extraembryonic populations. In the projections, cell types are color-coded based on their annotations in the respective atlases. (b) Projection of independently published CS6 human embryo transcriptomes from Xiao et al. (2026), showing the distribution of amniotic mesenchyme, connecting stalk, placental mesenchyme and yolk-sac mesenchyme within the fixed reference. (c) Projection of second-trimester smooth-chorion transcriptomes from Marsh et al. (2022), showing cytotrophoblast (CTB), syncytial/fusing TB, invasive EVT and mesenchymal populations, including cycling mesenchyme. In (b,c), gray indicates the reference and colored points indicate the independently annotated query populations. (d) Dot plot showing selected genes associated with embryonic mesoderm, early xEMm and regionally specialized extraembryonic stromal populations across the integrated reference. (e) Expression of *BST2*, *KLF4* and *APOA2* across the integrated reference and projected *in vitro* xEMm transcriptomes. Left, day-6 and day-12 query projections. For each gene, red indicates expression in the reference and green indicates expression in the projected *in vitro* cells. Boxed regions highlight the corresponding extraembryonic mesodermal populations.

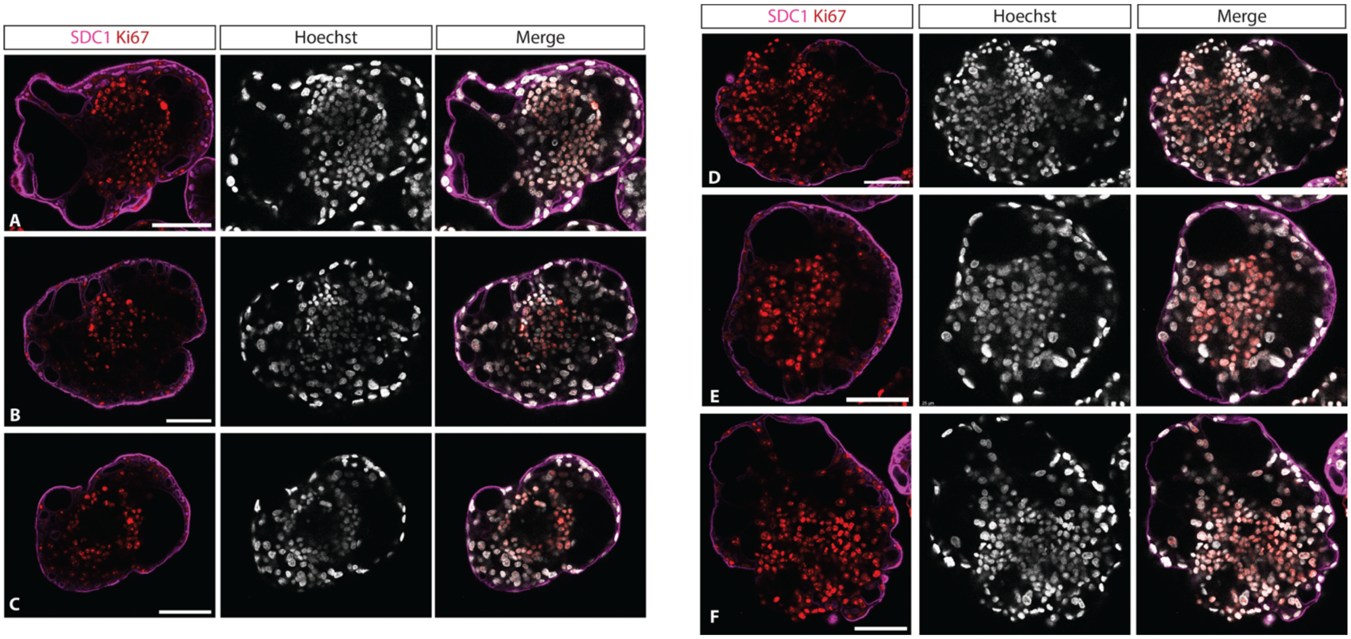


**Supplementary Figure 5 | Additional representative examples of assembloid models illustrating the ordered chorionic organization.** A and B reproduced from main figure. Scale bar, 100 μm.

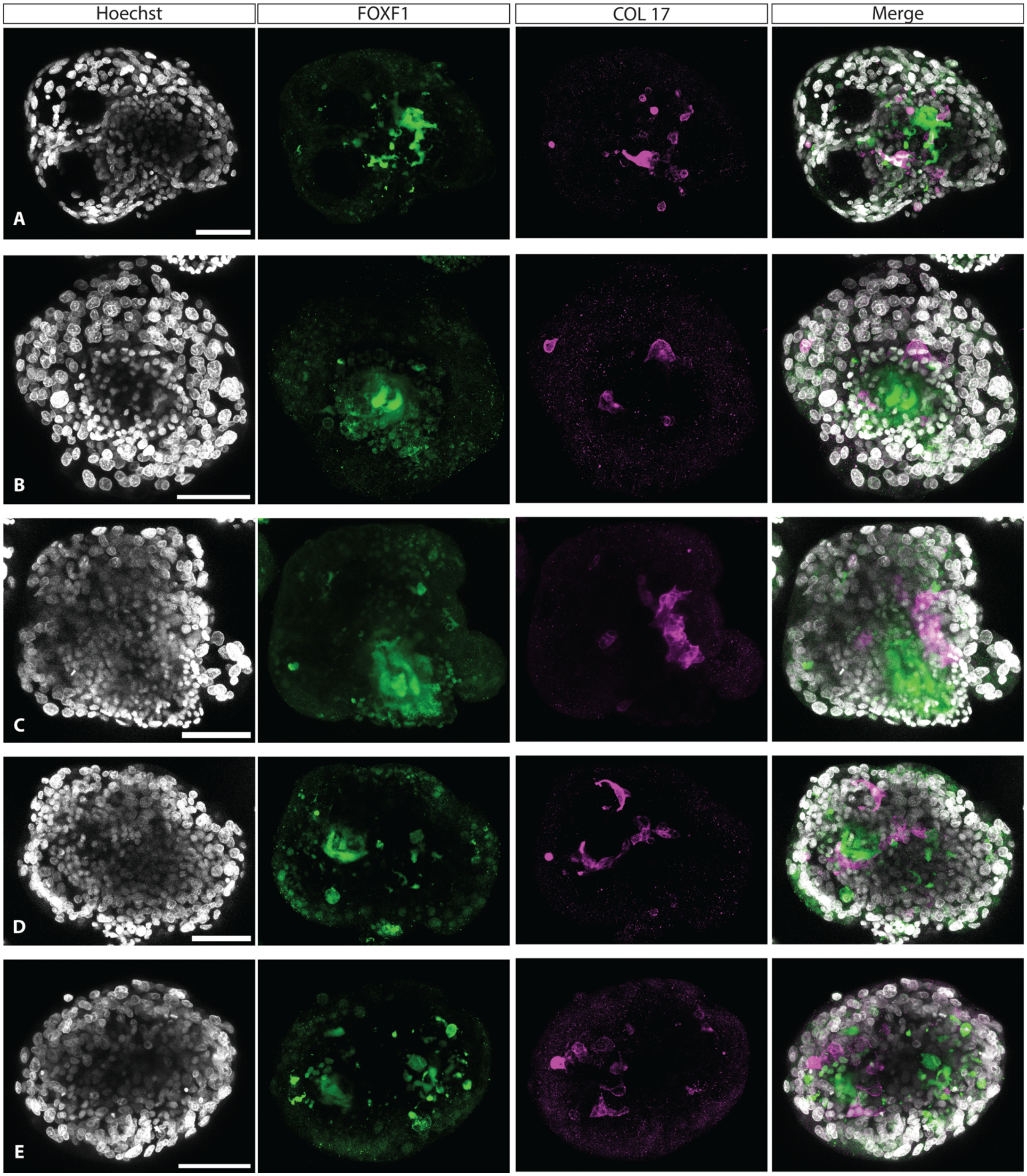


**Supplementary Figure 6 | Additional representative examples of assembloid models illustrating COL 17 expression lining the stromal core.** Scale bar, 100 μm.
